# Discrete Neural Coding of Visual Stimuli in the Kemeny Rank Space

**DOI:** 10.64898/2026.12.16.774407

**Authors:** Yiyin Zhou, D. Frank Hsu

## Abstract

Rank-based neural representation has been suggested as a method for encoding sensory information. For instance, in vision, this method is known as rank-order coding, where visual stimuli are represented by the ranking of responses from a population of visual neurons. Previously, a decoding method using a look-up table (LUT) trained on natural images could achieve a recognizable recovery with a signal-to-noise ratio (SNR) of up to 15dB. However, the full representational capability of rank-based representation has not been fully established, particularly regarding whether information is lost by exclusively using the rank of a neuronal population.

The present work addresses these questions by introducing the Kemeny rank space as a framework for signal representation. We formally investigate the relationship between continuous stimuli and their discrete representation using the ranks of a neuronal population. We formalize the encoding process by introducing the notion of a scoring system that includes a score function, a rank function and a rank-score function. We then derive reconstruction algorithms for recovering the input stimuli from full rank function, partial rank function as well as under noisy conditions. We demonstrate that, with ∼ 22, 000 neurons - the same number of neurons as in the LUT-based algorithm - natural images can be recovered with an 80dB SNR, almost loss-free.

Importantly, this is accomplished without the need for any training. We show that the representation in the Kemeny space can be considered as a simultaneous discretization and quantization scheme, and the SNR increases log-linearly as the number of neurons increases. Furthermore, we demonstrate that the representation is robust to noise. The result we obtained here suggests that under appropriate conditions, rank function of the population response can be used to faithfully represent sensory stimuli in the absence of an exact score function. This opens new avenues for understanding neural processing within the Kemeny rank space representation.

## 1 Introduction

Humans can recognize a person in 150 milliseconds [1]. Many animals can react to an odorant in a few hundred milliseconds [2] or even less [3]. There is simply no time for neural circuits to settle to steady-state before performing the processing or recognition. What this suggests is that sensory signals are processed by the brain circuits very rapidly. This calls for a representation of the signal that enables such rapid processing.

Neural coding concerns how information is represented at different regions of the brain and nervous system. At its core, it asks what, how and with what precision information is represented in the spatiotemporal patterns of neural activity [4]. A fundamental understanding of the neural codes employed by biological systems is essential for interpreting neural computation, perception, decision-making, and memory. Without such understanding, inferences about neural processing mechanisms or memory access remain elusive. As a result, deciphering the neural code has long been recognized as one of the central challenges in neuroscience.

Early studies in neural coding have established foundational experimental and analytical methods for identifying the features encoded by individual neurons [5, 6]. Classic approaches such as receptive field mapping and tuning curve analysis have provided critical insights into how neurons respond selectively to specific stimulus attributes [7]. However, neural computation is inherently distributed, and many cognitive and sensory functions emerge from the coordinated activity of large populations of neurons [8, 9]. With recent advances in experimental techniques enabling large-scale, simultaneous recordings of neural populations [10, 11], it has become increasingly clear that a comprehensive understanding of neural coding must extend beyond single neurons to population-level representations. This shift calls for new theoretical frameworks and analytical tools capable of characterizing how information is collectively encoded by neural ensembles.

Early visual system represents visual stimuli by a population of neurons at various stages, *e*.*g*., the retina, the Lateral Geniculate Nucleus (LGN) and the primary visual cortex. At each stage the neuron’s responses can be characterized by their receptive fields. However, there are different views on the representation of the strength of the feature response. The simple view is that the amplitude of extracted by the receptive fields are encoded as firing rate of the neurons [12]. This rate-coding considers the individual timing of spiking events to be stochastic. Bayesian decoding has been a popular method to characterize the content of the stimuli [13].

Temporal coding, however, assumes that the timing of spikes to play a more central role in the representation of stimuli. In certain cases, the precision of the animal behavior cannot be explained by a simple rate-based read. For example, barn owls can detect the difference between two ears with millisecond precision to locate a prey [14]. In vertebrate retina, it has been shown that the response of RGCs to natural stimuli are far more precise than traditionally thought [15, 16]. Recently, recording from human anterior temporal lobe suggested that temporal order in which neurons fire during brief bursts of coordinated activity carries complementary, non-redundant information from spike rates [17].

Representation of stimuli with relative spike timing is also supported by theoretical results. For example, the Video Time Encoding Machine proves that space-time varying visual stimuli can be faithfully represented by the spike times of a population of neurons [18]. Therefore, the discretization of continuous visual stimuli takes place in not only discrete neurons but also the spikes are considered generalized sampling.

A different type of temporal coding is called the population temporal coding, and the relative timing of spikes among a population of neuron is considered to represent information, rather than the spike timing of individual neurons. Rank order coding (ROC) proposed by Thorpe and colleagues [19] provided the first clue of that a set of discrete ranks, rather than exact amplitudes can be utilized for representing visual stimuli. This was achieved by comparing the first spike generated by each of the neuron in the population. Evidence of rank-order coding has been found in different sensory systems in experiments, such as early vision [20, 21], and olfactory system [22, 23, 24, 25], despite the different ways this coding scheme is called.

Rank order is combinatorial in nature. Combinatorics becomes more powerful as the number of items increases, but at the same time the complexity to find such permutation also increases. As to figure out the order, it may take a huge number of comparisons. However, in the neural system, this could be done naturally by mapping the responses into the spike domain. The neuron with the first arrived spike is ranked first, and so on so forth. Since the first spikes are needed to represent a static input, the rank order code supports the idea of rapid coding for information representation.

While it has been shown that images encoded by rank order code can be recovered to the extent that is visually similar [19, 26, 27], how exact can a rank order code represent an image has not been formally described. The recovery of visual information largely depends on a progressive algorithm that is based on an empirical look-up table (LUT) learned from an ensemble of training images [19]. Even though this simple and efficient recovery provides visually appealing reconstruction of the original images, the error can still be large and it only applies to natural images. Recently, another rank-based coding scheme has been proposed for representing arbitrary discrete sequences that relies on the randomness of code dictionary and using belief voting for decoding from ranks [28].

Around the time when ROC was conceived, relationship and interplay between scores and ranks has been formalized in a series of studies in the context of combinatorial fusion analysis [29, 30, 31] based on rank-score function (RSF) and cognitive diversity (CD) [32]. These studies provides a powerful framework for combining multiple approaches to improve computational learning/modeling [33, 34] and artificial intelligence (AI) tools for classifier ensemble [35], AI value alignment [36] as well as scientific discovery and decision making [37].

In this paper, we formally investigate the relationship between continuous stimuli and the discrete representation of them using the ranks of a population of neurons. We ask whether an image can be faithfully recovered from the rank of the neurons in response to the stimulus. In particular, we do not limit ourselves by using only biologically plausible decoding scheme. Rather, we focus on the decodability of rank-based neural code, which leads to an interpretation of the amount of information of an image carried by this code.

This paper is organized as follows. In Section 2, we provide an overview of rank-encoding for visual stimuli, and introduce the Kemeny rank space to formally define describe the representation of image in this space. We then present reconstruction algorithms to recover visual stimuli from only the rank, under several variants of the encoding. In Section 3, we systematically evaluate the reconstruction algorithm and demonstrate that rank-encoded images can be recovered with high fidelity, thus showing that visual information can be faithfully retained using only ranks and in the absence of the exact value of response. In Section 4, we perform additional experiments to analyze the condition under which signals can be recovered and provide insights into the relationship between quantization and the representation in the Kemeny rank space with large but finite number of elements. In Section 5, we provide a brief discussion and relate the coding scheme with other rank-based information representation schemes.

## 2 Consistent Recovery of Rank-Encoded Stimuli

In this section, we present the main architecture of signal representation in the Kemeny rank space, as schematically depicted in Figure 1. We will use visual stimuli (images) as the primary inputs when introducing the architecture, as shown in Figure 1, yet it can be similarly applied to other types of stimuli such as time-vary signals. In Section 2.1, We provide an overview of encoding images using ranks and formalizing the encoding process by introducing the notion of a scoring systems [31] on the set of neurons (see also Figure 1 left block). This scoring system include a score function, a rank function, and a rank-score function (RSF). In Section 2.2, we introduce the Kemeny rank space (v.s. the Euclidean score space) as the architecture of the rank function and the encoding space of the stimuli (see also Figure 1 middle block). In Section 2.3, we provide algorithms to decode the original visual stimuli from (only) the ranking of neurons in the Kemeny rank space (see also Figure 1 right block).

**Figure 1.**
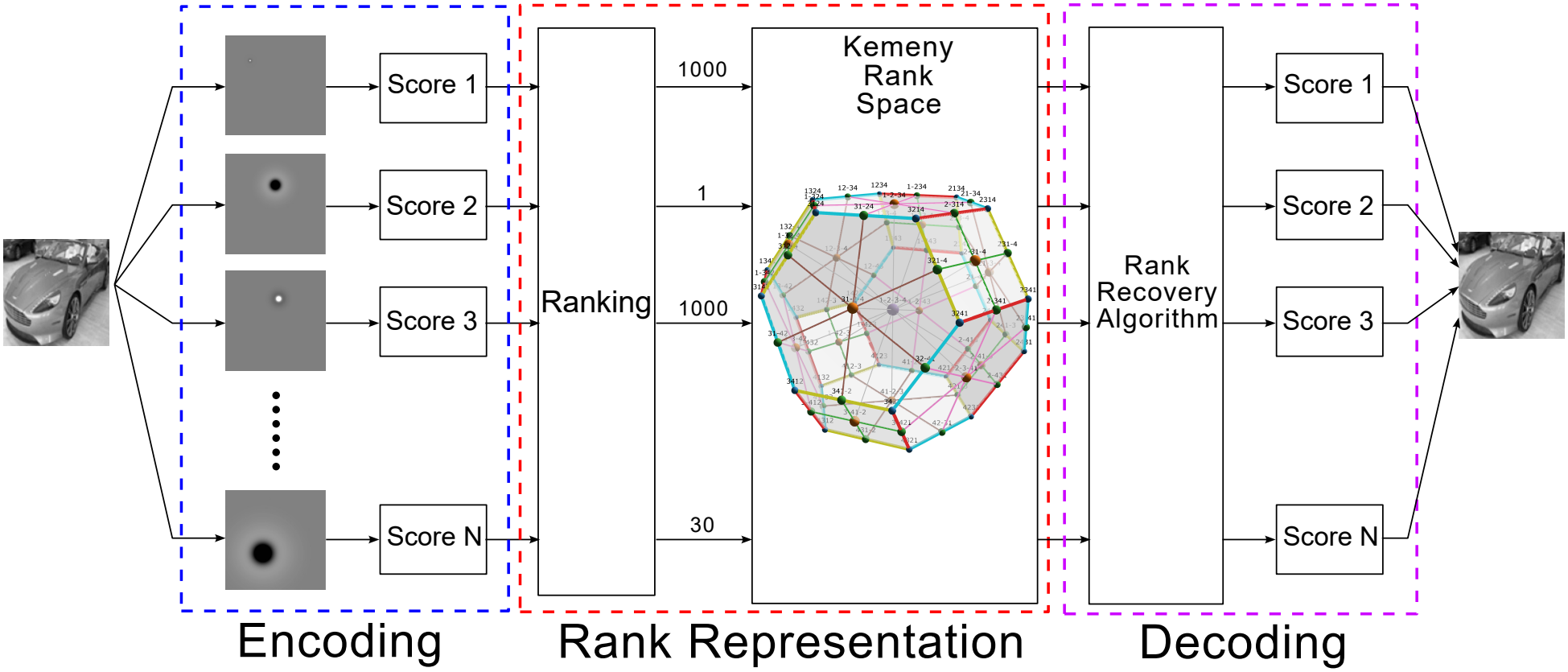
Architecture of neural coding of visual stimuli in the Kemeny rank space. An image is encoded by a population of neurons each consisting of a receptive field and a biological spike generator (blue block, left). The neurons are then ranked based on the arrival of the first spike, thus the image is represented in the Kemeny rank space (red block, middle). This neural code represented in the Kemeny rank space can be used to recover the original image (magenta block, right)

### 2.1 Rank Encoding

We consider a set *D* of *N* neurons, where *D* = {*d*_1_, *d*_2_, …, *d*_*N*_}, at one stage of the early visual system, *e*.*g*.,, the Retinal Gangalion Cells (RGCs) at the output of the retina [38], and simple cells in the primary visual cortex (V1) [6, 39]. The receptive fields of these neurons can be characterized by linear filters [7]. For simplicity, we consider here spatial-only receptive fields as the encoding discussed in this paper primarily consider the encoding of a static images. Let us denote the receptive fields of each neuron by 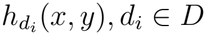. For each image *I* = *I*(*x, y*), the output 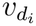 of the receptive field of neuron *d*_*i*_ amounts to

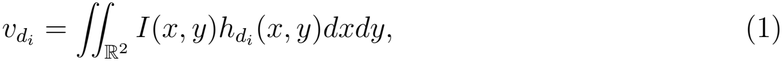

where ℝ denotes the set of real numbers.

The output of each receptive field is typically fed into a biophysical spike generator (BSG) such as a Hodgkin-Huxley neuron [40, 18] or a phenomenological neuron model such as a leaky-integrate-and-fire (LIF) neuron [41]. We assume here that given the same initial condition, the larger the output *v*_*di*_ of a receptive field is, the earlier the neuron will fire its first spike in response to the image onset. This is often the case in most of the point neuron models and as observed in experiments [20].

For simplicity, let us first omit the spike generation process here and only consider the ranking of the outputs of the linear receptive fields (see also Section 5 for more discussion).

We define a *score function s*_*I*_ : *D* → ℝ and

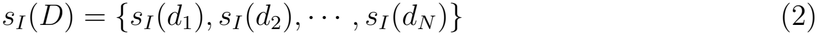

with

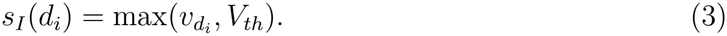

that represents the output of the receptive field of each neuron in the set *D*. The rectification of 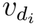 with a threshold *V*_*th*_ models the thresholding in a neuron model’s response to a current injection [42].

We also derive a *rank function r*_*I*_ : *D* → ℕ and

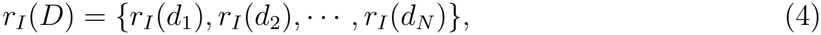

obtained by sorting the score values *s*_*I*_(*d*_*i*_) for all *d*_*i*_ ∈ *D*. Based on *s*_*I*_ and *r*_*I*_, the *rank-score function (RSF)* is defined [29, 30] as *f*_*I*_ : ℕ → ℝ, where

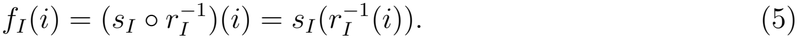

Here, each encoded image *I* is treated as a scoring system on the set *D* of *N* neurons consisting of a score function, a rank function and a RSF function (see [29, 30, 31, 34] and Section B.1 in the Supplementary Material). Rank encoding refers to the representation of the image *I* using only the rank function on the set of neurons. In other words, the exact responses of the receptive fields of the neurons, or equivalently, the score function *s*_*I*_ is not available, but is reduced to a rank.

Equivalently, based on our previous assumption that the larger 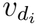 will produce the first spike earlier, we can obtain the rank function of the scoring system by the order of the first arriving spike of each neuron in the next processing stage. In other words, the first spikes become a proxy of the the score function. The rank function can be naturally obtained based on the order of arriving spikes without the need for an explicit sorting the score values.

Note, however, that we need to distinguish between ordering and ranking (see Section B.2 in Supplementary Matrial). Therefore, instead of adopting the name rank-order coding that has prevailed in the neuroscience literature for this particular encoding scheme [19, 43, 21], we will more generally call it rank encoding, as the encoding is based on the rank function of the scoring system.

#### Example 1.

*Here, we consider an example with images at a resolution of* 128 × 128 *pixels. An ensemble of neurons with differently-sized Difference of Gaussian (DoG) receptive fields*

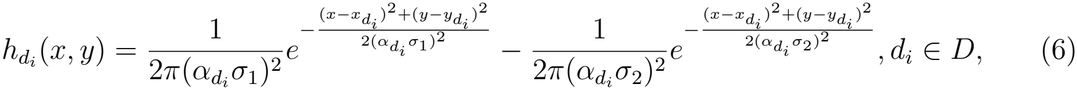

*is centered at* 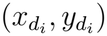, *with* 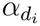*a dilation factor, and σ*_2_ = 3*σ*_1_ *according to experimental characterization of retinal RGCs [44]. Each receptive fields* 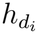 *is normalized such that the response of the neuron is 1 when applied to an image that is the same as the receptive field*.

*In Figure 2A, we depict the receptive fields at each dilation factor*.

*A total of* 21840 *ON-cells are used, and the same number of OFF-cells are used. For simplicity, we consider each ON-cell has a corresponding OFF-cells of which the center of receptive field coincide with the ON-cell. However, the framework does not exclude other configurations such as a slightly shifted OFF-cell grid [45]*.

*Considering two different images of cars (Figure 2B) as two different scoring systems, we depicted in Figure 2(C-E) their respective score functions, rank functions and rank-score functions (RSFs)*.

**Figure 2.**
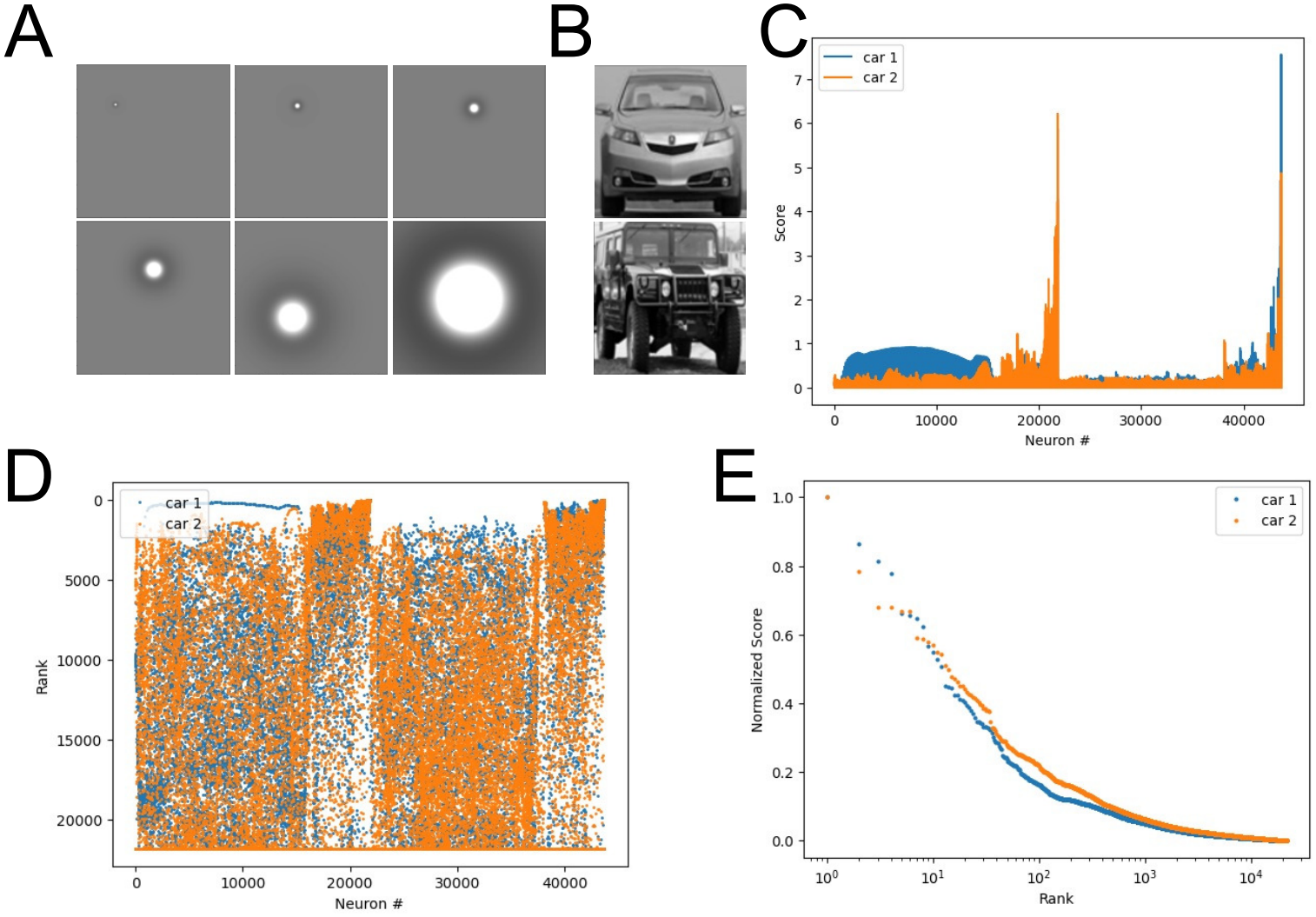
Example of rank encoding. (A) Example receptive field at each dilation scale. Number indicates the total number of ON-cells at each scale. (B) Two example images of vehicles encoded. (C) Score function for each image. (D) Rank function for each image. (E) Rank-score function (RSF) for each image.

### 2.2 Representation of Images in The Kemeny Rank Space

To formally treat the space of the outputs of the rank encoding, the Kemeny rank space is considered. An overview of the Kemeny rank space can be found in Supplementary Information Section B.3.

Let *ℛ*_*N*_, *N* ∈ ℕ denote the set of all possible rankings (with or without ties) of *N* objects. An element *A* ∈ *ℛ*_*N*_ is an *N*-tuple with natural number values that are less than or equal to *N*. A smaller number indicates a higher preference to the data item. The cardinality of the set *ℛ*_*N*_ amounts to [46, 47]

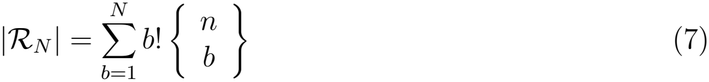

where 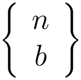 is the Stirling number of the second kind (see also Supplementary Material B.4).

#### Definition 1.

*The Kemeny rank space K*_*N*_ *is a metric space* (*ℛ*_*N*_, *d*_*K*_), *with the distance defined by the Kemeny metric*

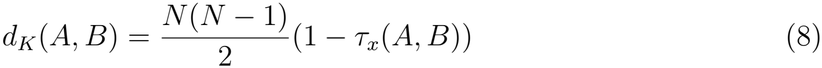

*where τ*_*x*_ *is the Emond-Mason rank correlation function [48]*

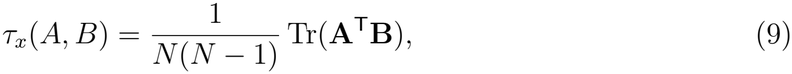

*where A, B* ∈ *ℛ*_*N*_ *are two weak ordering of N objects that are each represented using the N* × *N score matrices* **A** *and* **B**, *respectively, where*

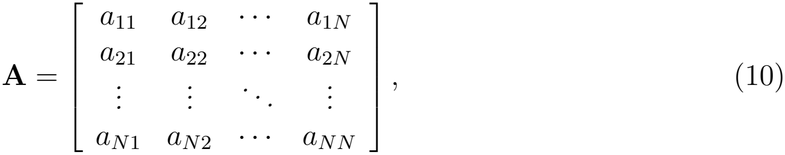

*with*

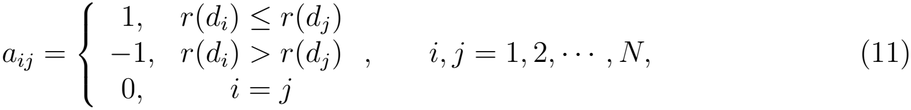

*and* **B** *is similarly defined, [37]*.

We note that the score function *s*_*I*_(*D*), w.r.t. the image *I*, of the *N* neurons *D* = {*d*_1_, *d*_2_, · · ·, *d*_*N*_} has function values in the set of real numbers ℝ while the rank function *r*_*I*_(*D*) has function values in the set of natural numbers ℕ. As such, the Kemeny rank space consists of all possible rankings *r*_*I*_(*D*) (with or without ties) on *N* neurons *D* = {*d*_1_, *d*_2_, · · ·, *d*_*N*_} w.r.t. the image *I*.

Rank coding of images with *N* neurons can be considered as a mapping *g* : *ℒ*_2_(ℝ^2^) → *K*_*N*_, where *ℒ*_2_(ℝ^2^) denotes the space of square-integrable functions on ℝ^2^.

### 2.3 Reconstruction from Rank Encoded Images

#### 2.3.1 Image Reconstruction from Full Rank Function

To continue, we first describe the typical method to recover the original image from the scores. Suppose that the decoder receives all the scores *s*_*I*_(*d*_*i*_), *d*_*i*_ ∈ *D*. The information available at the decoder is the scores and the receptive fields/filters for each neuron. The scores are considered *samples* of the image [18]. One way to reconstruct the image is to obtain an image as a weighted sum of the receptive fields (see also Supplementary Material Section A)

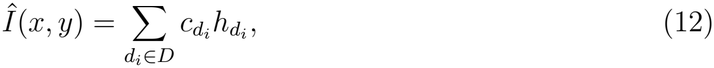

if the collection of receptive fields form a frame [49].

The goal of the decoding is to minimize the difference between the received scores and the scores obtained by appling the same sampling functions on the recovered image *Î*. Formally, let us denote the scores obtain from applying the same sampling functions on *Î* as *s*_Î_ (*d*_*i*_), *d*_*i*_ ∈ *D* and

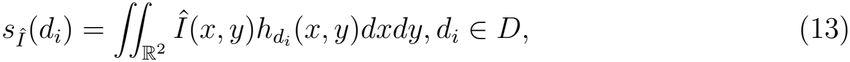

and plugging (12) into (13) we have

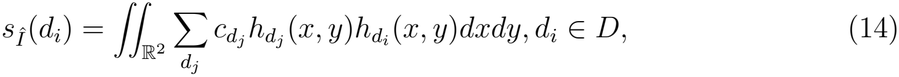

or

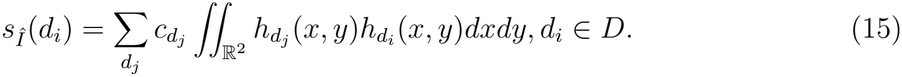

Let the matrix **G** where

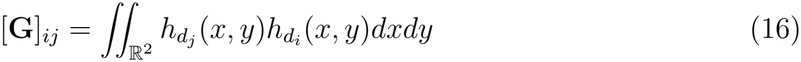

(15) can be written in matrix form as

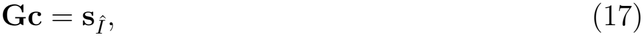

where 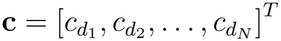, and **s**_Î_ = [*s*_Î_ (*d*_1_), *s*_Î_ (*d*_2_), …, *s*_Î_ (*d*_*N*_ )]^*T*^.

To obtain the least squares solution

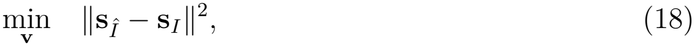

where **s**_*I*_ = [*s*_*I*_(*d*_1_), *s*_*I*_(*d*_2_), …, *s*_*I*_(*d*_*N*_ )]^*T*^ the coefficients of the recovered image are

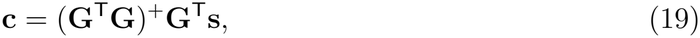

where (·)^+^ denotes the Moore-Penrose pseudoinverse.

Now suppose that the scores are not available at the decoder, but only the ranks **r**_*I*_ = [*r*_*I*_(*d*_1_), *r*_*I*_(*d*_2_), …, *r*_*I*_(*d*_*N*_ )] is available. We can try to use a similar method to recover the image from rank function alone.

Consider again that the image is recovered by Eq (12), and we have the score function as defined by Eq (15). We map these scores to a rank function **r**_*Î*_ (*D*) = [*r*_*Î*_ (*d*_1_), *r*_*Î*_ (*d*_2_), …, *r*_*Î*_ (*d*_*N*_ )] by sorting the score values *s*_*Î*_ (*d*_*i*_), *d*_*i*_ ∈ *D* (or equivalently getting the order of the arrival time of each neuron’s first spike). One possible way of formulating the recovery problem is to consider the Kemeny metric, between *r*_*I*_ and *r*_*Î*_. When the metric is minimized, the ranks produced by sampling *Î* is the same as that produced by sampling *I*. However, this method involves an objective that is neither convex nor differentiable everywhere.

Instead, to recover the image, we consider transforming the problem of minimizing the Kemeny metric to an equivalent feasibility problem.

##### Algorithm A.

*The reconstruction of the image from the rank function is given by*

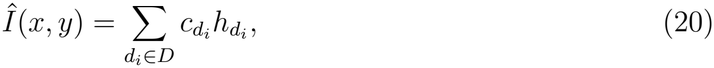

*where* 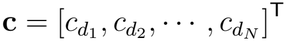 *is the solution to find*

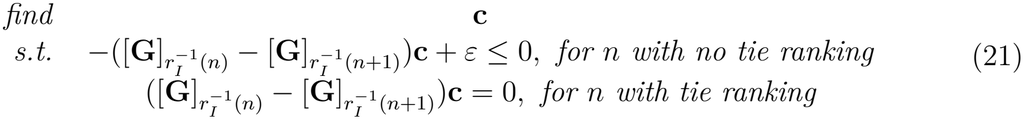

*with* [**G**]_*i*_ *denoting a row vector corresponding to the i-th row of the* **G** *matrix in eq*. (16), *and ε >* 0 *is a small value to guarantee two distinct scores*.

Note that the problem only involves linear constraints, and can be easily transformed to be solved as a linear programming. In other words, the decoding problem is to find the feasible polyhedral cone whose boundaries are defined by the rank function.

The above problem can be transformed into a minimization problem by introducing a logarithmic barrier function for the inequiality constraints and Lagrange mulitipliers for the equality constraints, and solved by interior point method [50]. Here, we simply use IPOPT [51] to solve the above feasibility problem. Note that there exists a trivial solution to the feasiblity problem that is **c** = **0**. However, interior poind method would prefer a point away from the boundary. Note that there must at least 1 non-zero feasible solution (the actual image encoded) that can produce the same rank function as the original image. When recoverying froma rank function that is not generated from an image, *e*.*g*., a random permutation of the integers 1 to *N*, the trivial solution **c** = **0** may be the only feasible solution to the problem, when such rank function can not be consistent with any possible input image. In this case, one would obtain a numerically close-to-zero vector as solution. The validity of the solution can be further verified by the Kemeny distance between the original rank function and the rank function generated by the recovered image. If the problem is infeasible except for **c** = **0**, then the Kemeny distance will be large.

Furthermore, formulating the decoding problem as a feasibility problem provides an important insight of the rank encoding. The essence of representation of images in the Kemeny rank space by *N* neurons is that ℝ^*N*^ in which the synthesis coefficients **c** live is devided into |*ℛ*_*N*_ | polyhedral cones, each defined by a ranking in the Kemeny rank space. Therefore, the rank encoding is the quantization of an image into one of these polyhedral cones using a discrete representation of ranks.

In principle, with the recent advances in contructing differentiable proxies to ranking operations [52, 53, 54, 55, 56], we can also construct the optimization problem as minimizing the Kemeny distance between the recovered rank and the target rank and apply gradient descent to obtain the reconstruction. While these methods work well for smaller problems, they often lead to slow convergence for large problems such as in vision where tens of thousands of items need to be ranked.

#### 2.3.2 Image Reconstruction from Partial Ranking

So far we have allowed both positive and negative score values at the outputs of the receptive field of the neurons, where positive values are ranked with lower values than negative values are ranked. However, neurons typically respond only to inputs that are above spiking threshold. This is the case, for example, at the RGC level in the retina where there are both ON RGCs that respond only to positive contrast and OFF RGCs that respond only to negative contrast, as described in Example 1.

Here, we consider a spike threshold that are applied to all neurons, for simplicity. Only the score values 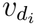 that are greater than the threshold value *V*_*th*_ are ranked. The rest corresponds to the neurons that do not spike. For example, *V*_*th*_ = 0 in Example 1.

To solve the problem in this setting, we can modify the feasibility problem in Eq (21). Assuming that the number of neurons that receive a ranking is *M*, we consider solving the following feasibility problem:

##### Algorithm B.

*The reconstruction of the image from partial rank function is given by*

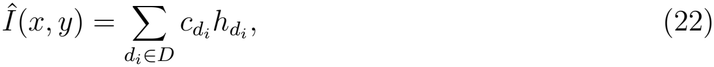

*where* 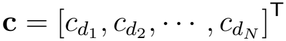 *is a solution to find*

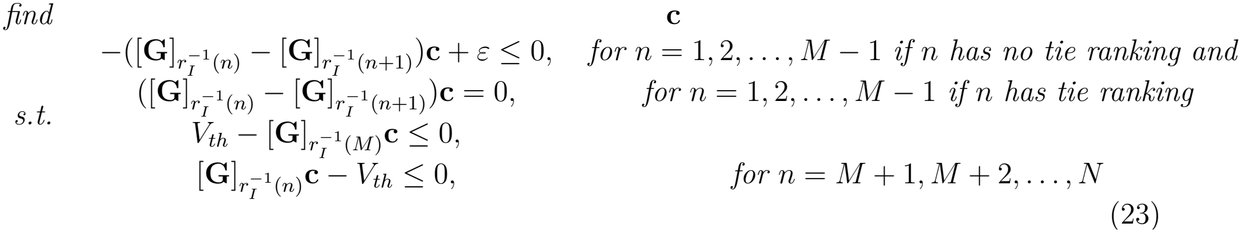

*with* [**G**]_*i*_ *denoting a row vector corresponding to the i-th row of the* **G** *matrix in eq*. (16), *and ε >* 0 *is a small value to guarantee two distinct scores*.

Optionally, we can impose additional constraints 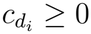, such that constribution of the ON- and OFF-receptive fields in representing the recovered images are nonnegative, similiary to their rectified responses (the nonnegative score function).

If the threshold *V*_*th*_ is unknown, then the feasibility problem can be stated as following:

##### Algorithm C.

*The reconstruction of the image from partial rank function is given by*

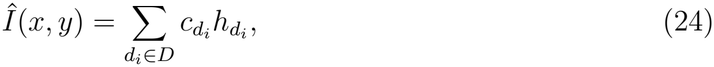

*where* 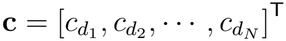 *is a solution to find*

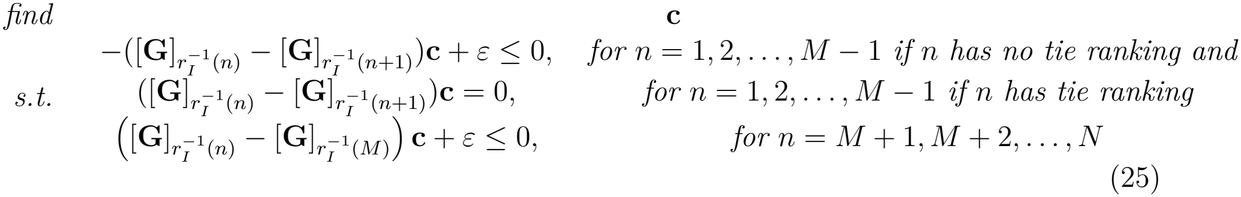

*and ε >* 0 *is a small value to guarantee two distinct scores*.

Node that even if a neuron do not receive an explicit ranking, it still convey some information about the stimulus, described by the last inequality constraint in both Eq (23) and Eq (25).

#### 2.3.3 Image Reconstruction under Spike Timing Quantization

So far, we have only considered real-valued score functions. In other words, the range of the score function is uncountable, and a tiny difference between the score value of two data items will rank one of the items before the other. In practice, however, we may not be able to discern a small difference between the score values of two data items and assign them equal ranks. This parallels the quantization effect in Analog-to-Digital Conversion (ADC). In the context of neural encoding, the quantization can be considered that the receiving neuron cannot discern the order of spikes arriving close to each other.

To model this effect, we modify the rank function as 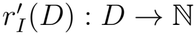 and

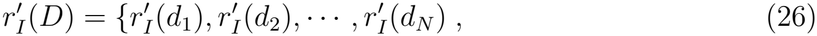

obtained by sorting the *quantized* score values 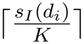, where ⌈·⌉ denote the ceiling operation and *K* is the quantization factor. The RSF is given accordingly.

We expect to have more equal ranking among the data items under quantization noise. In order to recover the stimuli from the rank function alone, we must recognize that equal ranking in this case does not necessarily mean equal score value (Supplementary Material Section C.3). Therefore, using equality constraints is no longer appropriate and may lead to failure in finding a feasible solution. In this case, we will only use the remaining fact that the items ranked higher still have higher score values, and set inequality constraints for each pair of items between two consecutively ranked groups. Of course, as the number of tie ranking increases, the number of inequality constraints will grow quadratically. Therefore, we formulate the recovery algorithm as following by introducing auxilliary variables **a** = [*a*_1_, *a*_2_, · · ·, *a*_*n−*1_], where *n* is the number of distinct rank values and *a*_1_ ≥ *a*_2_ ≥ · · ·, ≥ *a*_*n−*1_:

##### Algorithm D.

*The reconstruction of the image with quantization noise is given by*

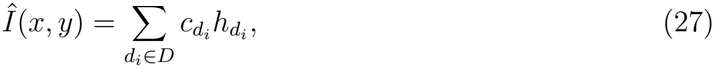

*where* 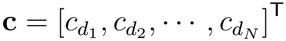 *is a solution to find*

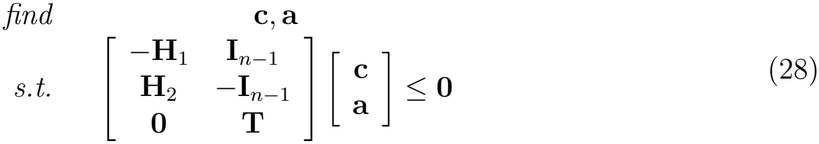

*where* **I**_*n−*1_ *is a* (*n* − 1) × (*n* − 1) *identify matrix*,

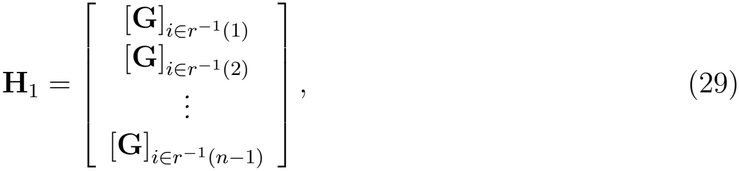

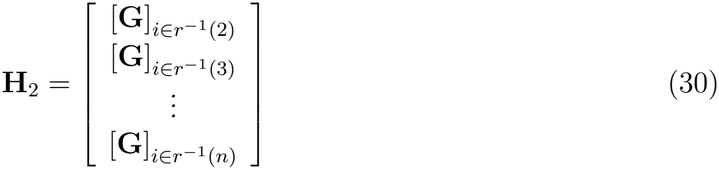

*with* 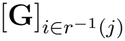 *indicating the rows of* **G** *correspond to the data items sharing rank j. These two rows of matrix equations bounds the data items with rank j, j* = 2, 3, · · ·, *n* − 1 *between their maximum value a*_*j−*1_ *and minimum value a*_*j*_, *and constraints the data items with rank 1 to be greater than a*_1_ *and the data items ranked last to be less than a*_*n−*1_. *Furthermore*, **T** *is a Toeplitz matrix*

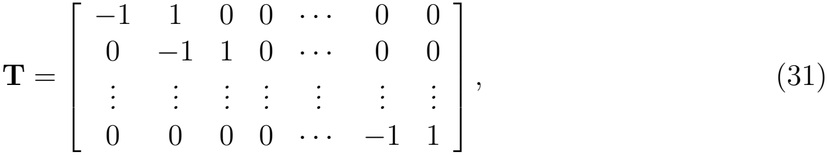

*and the last row of the matrix equation provides the constraints that a*_1_ ≥ *a*_2_ ≥ · · ·, ≥ *a*_*n−*1_. *Even though they are implicitly guaranteed by the first two sets of constraints and is not strictly required, we found it to help IPOPT to better converge to the exact rank*.

## 3 Evaluation of the Decoding of Rank-Encoded Stimuli

In what follows, we investigate the feasibility of the solution with respect to the number of neurons used in the encoding, and when such solution can be found, the quality of the recovered signal.

### 3.1 Recovering with Full Rank Function

We first consider the case where there is no separation of ON and OFF pathways, *i*.*e*., the rectification in Eq (3) is ignored, and the output of the receptive fields can take both positive and negative values.

In figure 3, we show the recovery of 3 different images based on the proposed algorithm, where the images are rank-encoded by the exact same 21840 neurons as in Section 2.1. The reconstruction algorithm can recover the natural image with high fidelity while *r* _*Î*_ approaches (almost) exactly as *r*_*I*_. Even the white noise image can be perfectly recovered.

**Figure 3.**
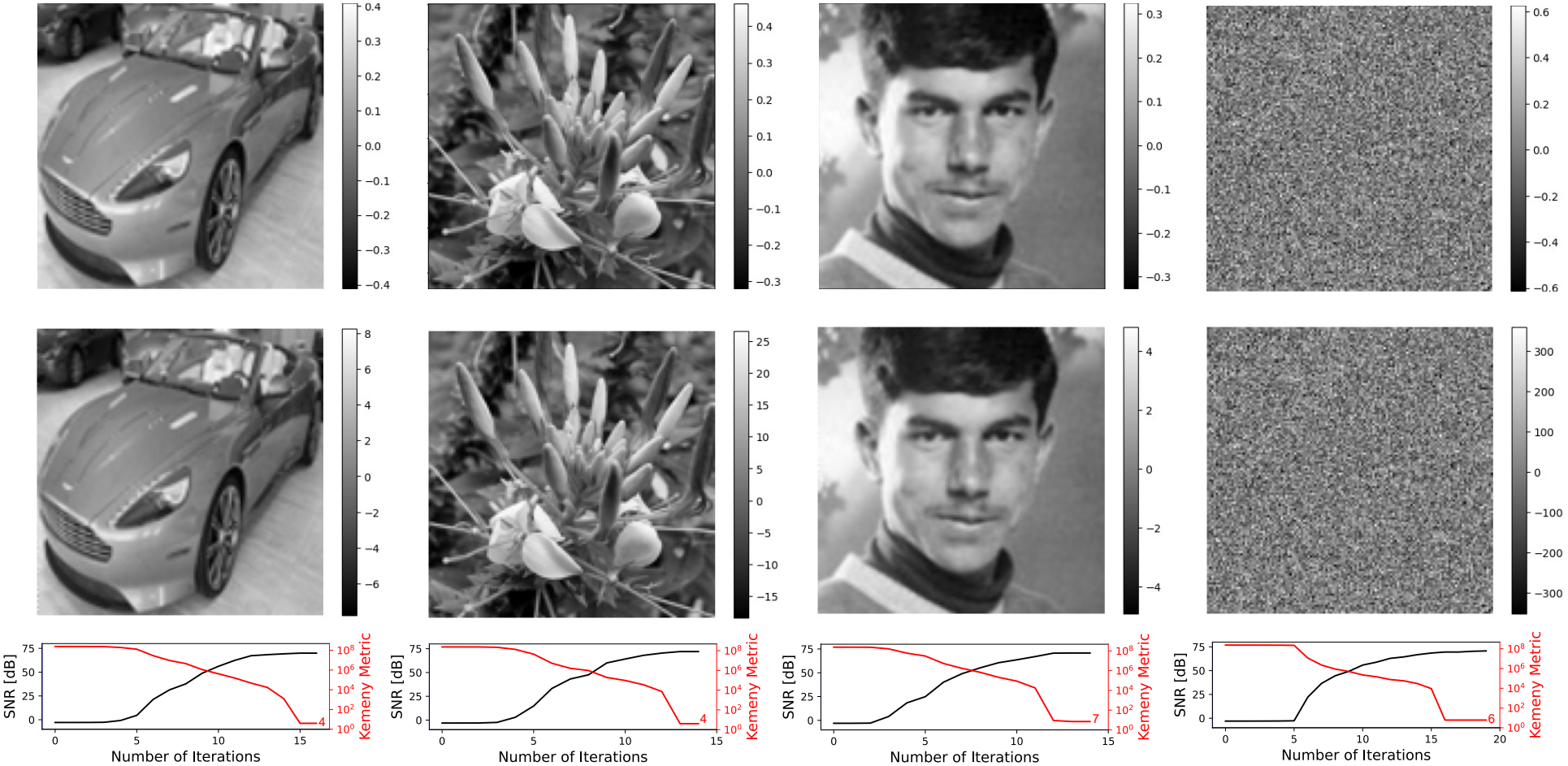
Recovery of images from constraint optimization. (top row) Three natural images and one random white noise image. (middle row) The recovery of the images from the encoded rank. (bottom row) The SNR of the rescaled recovered images (black) and performance of the rank-based recovery (red) as recovery algorithm progress through iterations. Images from [57] (see Data Availability Statement).

### 3.2 Recovering with Partial Rank Function

In Figure 4, we show the recovery of the same 4 images as in Figure 3 using ON-OFF RGCs. Here, the decoder is given the rank function derived from scoring function that is nonnegative. However, the decoder assumes no knowledge of the threshold. Therefore, we solved the feasibility problem as described in Eq (25). As shown in Figure 4, as the ranking of the output is reproduced in the recovered images, the quality of the recovery increases. All 4 images were reconstructed with a high fidelity, up to a scaling factor.

**Figure 4.**
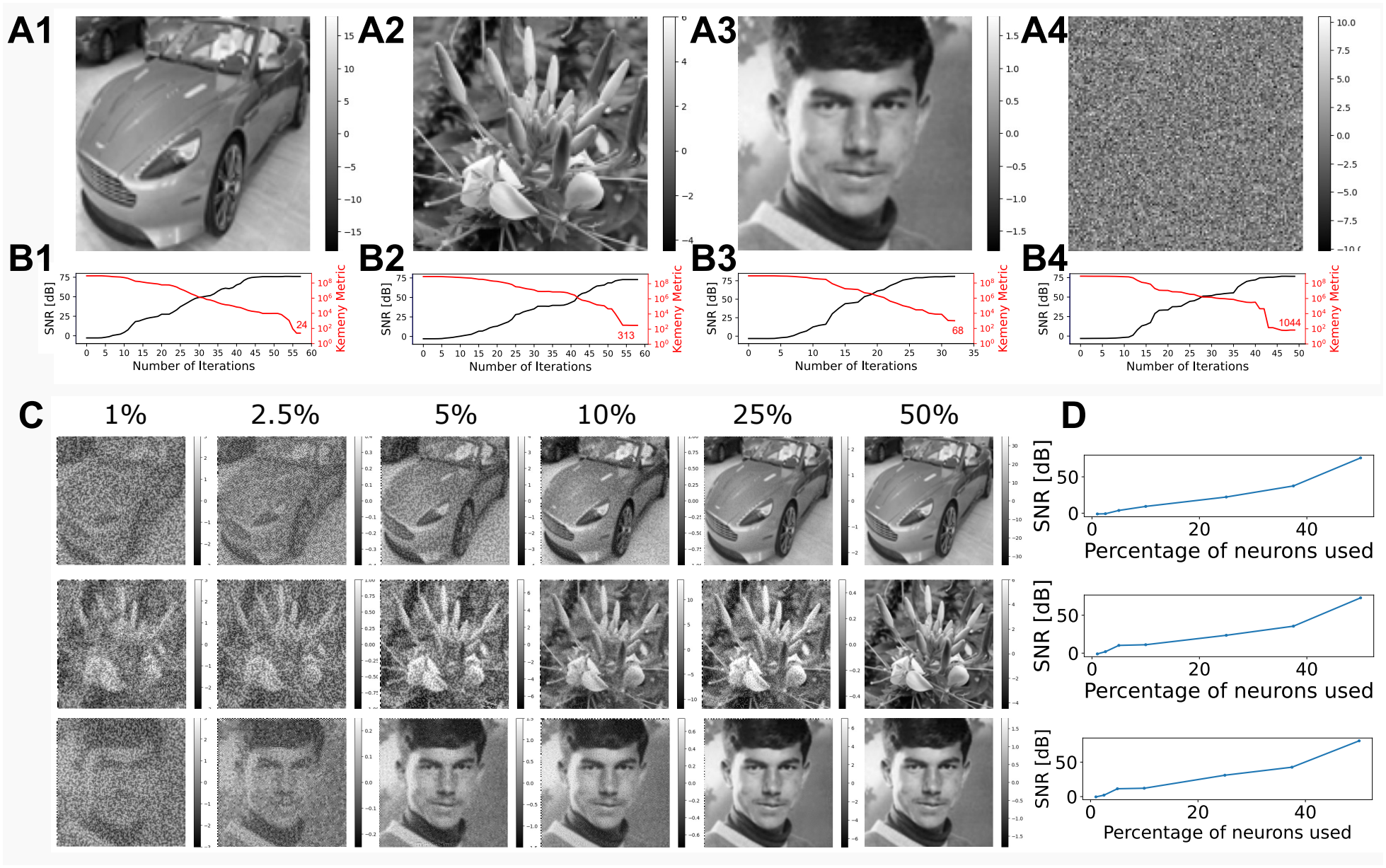
Recovery of images that are rank-encoded by ON-OFF RGCs. The same images as in Figure 3 were used. The rank order of neurons whose outputs of receptive fields are greater than 0 are used for recovery. The recovery process, however, has no knowledge of the threshold 0. (A1-A4) The recovery of the images. (B1-B4) The SNR of the rescaled recovered images (black) and performance of the rank order recovery (red) as recovery algorithm progress through iterations. Red number indicates the Kemeny distance between the original rank function and that of the recovered image. (C) Reconstruction of images from partial rank order. The recovery of 3 images, one on each row, using, from left to right, the top 1%, 2.5%, 5%, 10%, 20% and 50% rank order, respectively. (D) The SNR of the recovery as a function of the percentage of top ranked neurons used. Images from [57] (see Data Availability Statement).

Using the same ON-OFF RGCs, we then asked how much information about the image can be recovered from the ranking if only the top *K*-ranked neurons are available. Figure 4A shows, on each row, the recovery of 3 images when, respectively, the top 1%, 2.5%, 5%, 10%, 20% and 50% of ranking order is available. Note that bottom 50% of scores are always 0. Therefore, 50% of the rank order represent the maximum information that is carried by the rank order. Figure 4B provides the SNR of the recovered images as a function of the percentage of rank order available. It can be easily observed, from both the recovered images and their SNRs, that the reconstruction quality increases as more top ranks are available. However, the basic content of the image is discernible even only top 1% of ranks are available, albeit the stronger noise in the recovered images.

### 3.3 Comparing to Decoding Using A Look-Up Table

[19] and [43] investigated the use of a Look-Up Tables (LUT) to decode images from only the rank function by using the rank-score function.

To obtain the coefficients 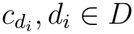 in Eq.(12), an LUT *g* : ℕ → ℝ (also see Supplementary Material Figure S9), was trained from a collection of images I = {*I*_1_, *I*_2_, …, *I*_*M*_} to get the most likely score of the rank *n*:

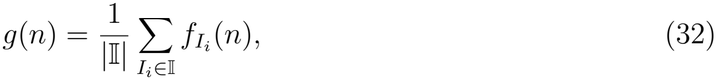

where *f*_*I*ᵢ_ is the RSF of the image *I*_*i*_.

The image is then recovered as

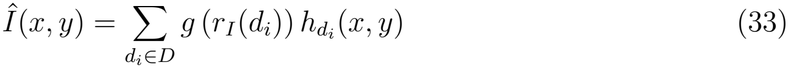

Pixel values of *Î* are then normalized to have zero mean and standard deviation of 0.16. The results are shown in Figure 5.

**Figure 5.**
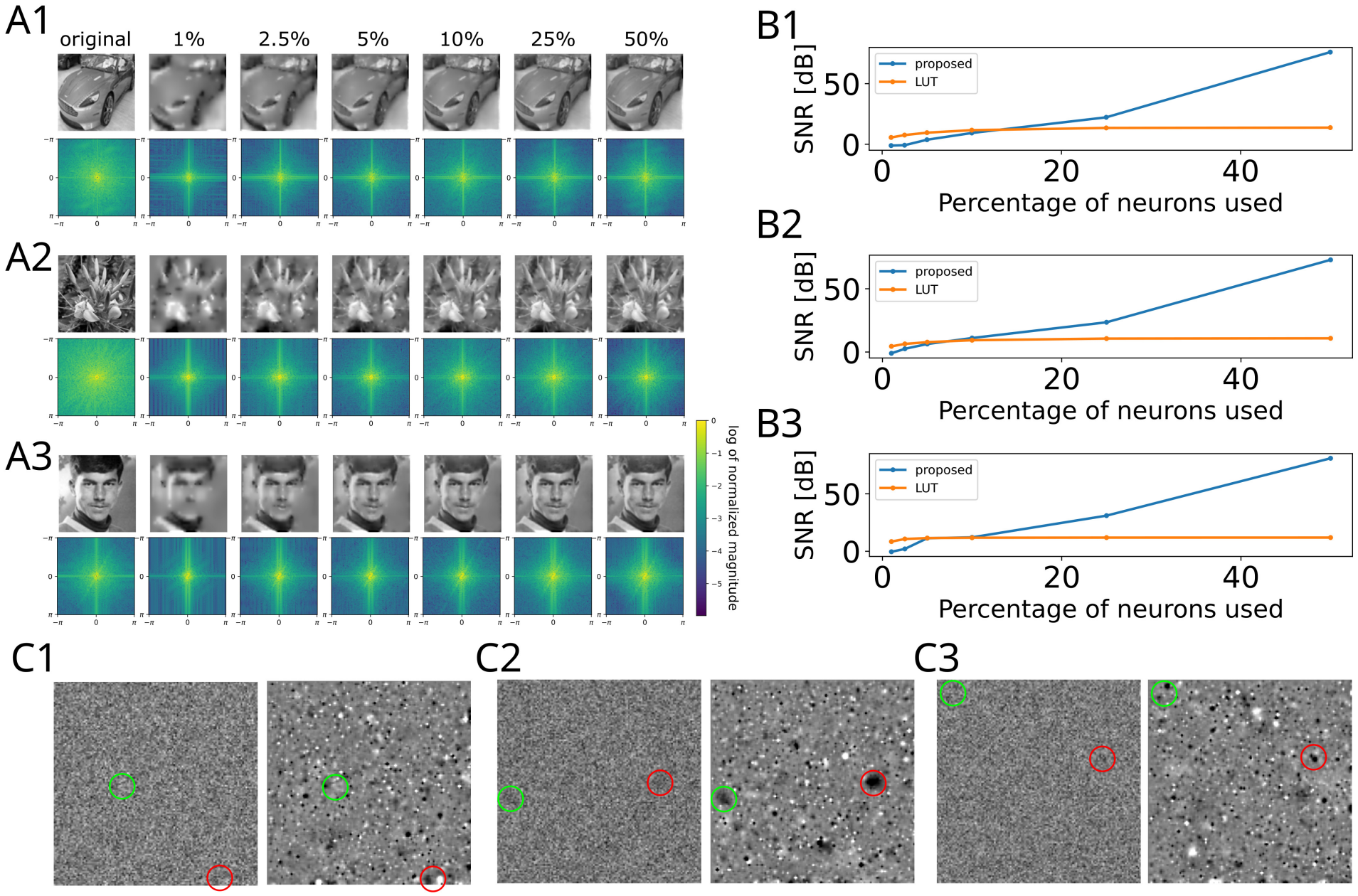
Comparison to recovery from rank order coded images using LUT method. (A1-A3) 3 different images and their recovery using LUT are shown on the top for each of A1-A3. Their corresponding spectrum are shown on the bottom. Left column: original images. 2nd-7th row: recovery using the top 1%, 2.5%, 5%, 10%, 25% and 50% ranked neurons. Images from [57] (see Data Availability Statement). (B1-B3) Comparison of recovery quality between the proposed method and the LUT method. SNR of the (B1) car image, (B2) flower image, (C3) person image, recovered using the proposed method (blue) and the LUT (orange) using the top percentage of the ranking. (C1-C3) Recovery of the noise image from using LUT trained from natural images. (left) Three randomly generated white-noise images. (right) The recovery of the noise images that are rank-encoded. LUT used in the recovery is trained on natural images, and the same as the one used in Figure 5. The recoveries, while having some resemblence of the constrast in the original images, as indicated by the circled out area, very different from the original images.

Clearly, such reconstruction algorithm suffers from two types of inaccuracy. First, in order for Eq (12) to provide a good reconstruction of *I* when the score function is known, *i*.*e*., 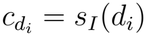, the set of receptive fields must form a tight frame [49]. It is unclear, however, if the configuration of the receptive field actually leads to tight frame. Second, the LUT itself introduces an error for each individual image that amounts to 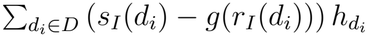. Surprisingly, when ROC is applied to natural images, such methodology already provides recoveries that are perceptually similar to the original images. In addition, this algorithm is computationally efficient.

Here we use 968 images of cars to obtain this LUT. In Figure 5(A1-A3) the recovery of 3 different images are shown. For each image, we used, respectively, the top 0.1%, 1%, 5%, 20% and 50% ranked neurons for reconstruction. The success of the LUT method can be largely attributed to the fact that natural image statistics follows a 1*/f* power law [58]. It, however, will be not work with an image with different statistics. For example, in Figure 5(C1-C3), we start by performing rank encoding on 3 white-noise images. The recovery of the images from the rank order using LUT is completely different from the original noise images.

In Figure 5 and Table 1, we compare the performance of recovery using the proposed feasibility algorithm and the LUT method. Even through at low percentage, the LUT method has slightly higher SNR, the performance quickly plateaud as the percentage of the top ranking used to recover the image increased. As can be seen from the recovered images, the higher frequency content of the images are not recovered well using the LUT method. Most of the neurons whose receptive fields covering higher frequency range are ranked lower. The LUT method failed to capture these information potentially due to fact that the learned RSF can no longer accurately or consistently reflect the ranking. By contrast, Algorithms A and B were able to improve as more ranking becomes available.

**Table 1:** Comparison of recovery quality between the proposed method and the LUT metho.

| Image | Metric | Method | 1% | 2% | 5% | 10% | 25% | 50% |
|---|---|---|---|---|---|---|---|---|
| Car | SNR (dB) | Proposed | −1.08 | −0.78 | 3.74 | 9.30 | 22.22 | 76.02 |
|  |  | LUT | 5.62 | 7.59 | 9.55 | 11.64 | 13.47 | 13.73 |
|  | MSE | Proposed | 2.41 × 10<sup>−2</sup> | 2.25 × 10<sup>−2</sup> | 7.94 × 10<sup>−3</sup> | 2.21 × 10<sup>−3</sup> | 1.13 × 10<sup>−4</sup> | 4.70 × 10<sup>−10</sup> |
|  |  | LUT | 5.16 × 10<sup>−3</sup> | 3.28 × 10<sup>−3</sup> | 2.08 × 10<sup>−3</sup> | 1.29 × 10<sup>−3</sup> | 8.45 × 10<sup>−4</sup> | 7.97 × 10<sup>−4</sup> |
| Flower | SNR (dB) | Proposed | −1.01 | 2.56 | 6.33 | 11.08 | 23.51 | 72.88 |
|  |  | LUT | 4.49 | 6.42 | 7.81 | 9.34 | 10.63 | 10.83 |
|  | MSE | Proposed | 3.80 × 10<sup>−2</sup> | 1.67 × 10<sup>−2</sup> | 7.01 × 10<sup>−3</sup> | 2.35 × 10<sup>−3</sup> | 1.34 × 10<sup>−4</sup> | 1.55 × 10<sup>−9</sup> |
|  |  | LUT | 1.07 × 10<sup>−2</sup> | 6.88 × 10<sup>−3</sup> | 4.98 × 10<sup>−3</sup> | 3.51 × 10<sup>−3</sup> | 2.61 × 10<sup>−3</sup> | 2.49 × 10<sup>−3</sup> |
| Person | SNR (dB) | Proposed | −0.41 | 2.07 | 11.38 | 12.14 | 31.01 | 80.91 |
|  |  | LUT | 8.44 | 10.70 | 11.49 | 11.78 | 11.91 | 11.93 |
|  | MSE | Proposed | 2.33 × 10<sup>−2</sup> | 1.32 × 10<sup>−2</sup> | 1.54 × 10<sup>−3</sup> | 1.29 × 10<sup>−3</sup> | 1.68 × 10<sup>−5</sup> | 1.72 × 10<sup>−10</sup> |
|  |  | LUT | 3.03 × 10<sup>−3</sup> | 1.80 × 10<sup>−3</sup> | 1.50 × 10<sup>−3</sup> | 1.40 × 10<sup>−3</sup> | 1.37 × 10<sup>−3</sup> | 1.35 × 10<sup>−3</sup> |

## 4 Effect of Number of Neurons, Quantization and Noise on Retaining Information in Rank Encoding

### 4.1 Effect of Number of Neurons Used in Rank Encoding

Since the Kemeny rank space has a finite number of elements when the number of neurons is finite, error is inevitable when mapping an image or any elements from an infinite dimensional space of functions. In traditional analog-to-digital convertion (ADC), the sampling theorem shows that a continuous-time signal can be recovered if it is uniformly sampled with a minimum sampling rate that is twice the bandwidth of the signal. This suggests that there is a bijective mapping between bandlimited signals and discrete representation of the signal using samples. However, with finite number of samples, one always introduce error in the reconstruction. More importantly, additional error will be introduced in ADC as a finite number of bits are used to encode the amplitude of samples. This is knowns as the quantization error.

These concepts can be readily translated into errors introduced by representing images or signals in the Kemeny rank space. However, the error introduced by sampling rate, by finite number of samples, and by the error introduced during quantization have a combined effect in the Kemeny rank space. In this section, we examine some trends of error when the rank function is used to represent signals. For simplicity, we consider here one-dimensional (1d) signals instead of two-dimensional images such that we can test them in large number of repetitions.

We first consider using different values of *N*, the number of neurons, in the Kemeny space representation of 1d signals *u*(*x*). We encode 1d signals of 128 samples into rank order code with different number of neurons. This is done by increasing or decreasing the distance between the center of neighboring receptive fields of each dilation scale to achieve a sparser or denser diadic grid [18]. We then recovered the signal from the rank function in Kemeny rank space with corresponding number of neurons. We performed the same encoding and decoding for 1d signals of 256 and 512 samples. For each signal type, we randomly generated 50 different signals. The recover quality is averaged over the 50 signals for each Kemeny rank space representation.

In Figure 6(A), we show the averaged SNR of the recovery with respect to the ratio between the number of neurons and the number of samples (degree of freedom) of the signals. We can observe the following. First, the recovery quality goes through a phase transition between a ratio of 2 and 4, when the quality of recovery sharply increases. Note that only half of the neurons are used in the recovery as the other half is 0 due to the ON-OFF separation. This suggests that a minimum density / number of neurons is required to properly represent the signal in the Kemeny space, consistent with the sampling theorem.

**Figure 6.**
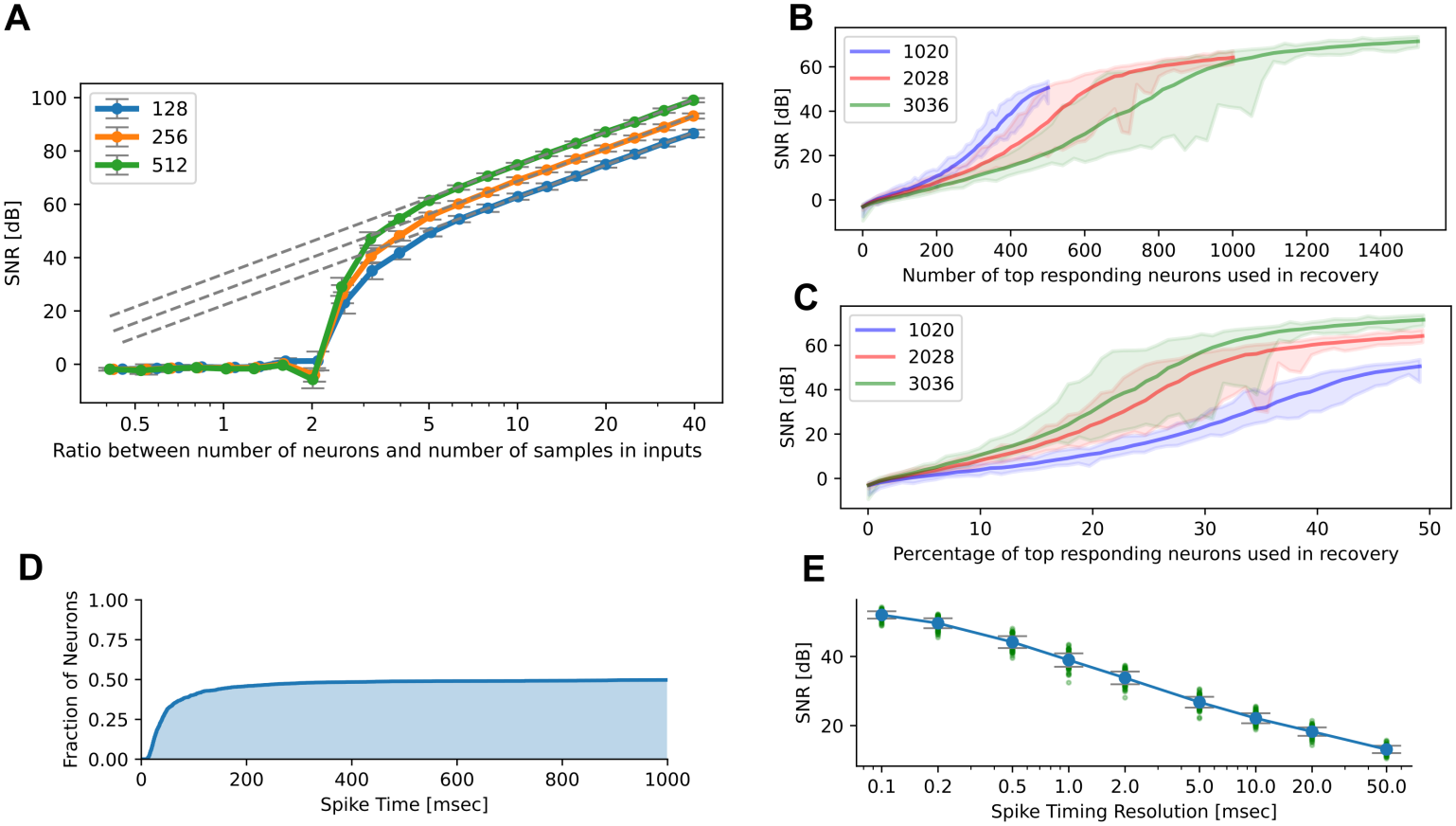
Effect of number of neurons, quantization and noise on rank encoding. (A) Relation between the SNR of recovered signal and the ratio between number of neurons and number of samples in the input signal. Solid line indicate the mean SNR of recover from 50 randomly generated signals. Error bar indicates 1 standard deivation. Gray dashed line is a linear regression of all tested points for ratio above 4. The slope the gray dashed lines are 40.45, 40.88, 40.87. (B) Using, respectively, 1020 (blue), 2028 (red), 3036 (green) ON/OFF neurons to rank-encode a signal with 256 samples. At the decoder, we assume we know the order of the top *n* neurons, then the recovered signal’s SNR is shown as a function of *n*. (C) Same as B but the recovered signal’s SNR is shown as a function of the percentage of top responding neurons used in recovery. (D) An example of the fraction of number of neurons that has generated first spike after the onset of image. (E) Effect of quantization noise on recovery. Dots connected by solid line shows the mean SNR of recovery over 100 randomly generated signals, against the quantization level (spike time resolution) spanning 0.1 millisecond to 50 milliseconds. Error bar indicate 1 standard deviation. Each single green dot is the SNR of individual recovery.

Second, after ratio 4, we can see that the SNR increases log linearly as the ratio (or the number of neurons) increases. A slope of approximately 12.2 dB per octave can well fit all three linear curves. This means that, for every additional bit used for ranks thus doubling the number of neurons, we gain 12.2 dB in SNR. Recall that in simple quantization used in analog-to-digital conversion, SNR will increase on average by 6.02 dB for every additional bit (doubling the possible number of values that it can represent) used. We argue the error in the recovery for a ratio above 4 is primarily introduced as quantization error as the linear increase in SNR is similar to the quantization error in traditional sampling. This error suggests that, even though there are infinite number of signals that can be mapped to a single element in the Kemeny rank space, their distance from the signal that is represented by that Kemeny rank space element can be bounded (on average).

Next, we ask how truncating the rank order affect the recovery quality. We fixed the signals to have 256 degree of freedom, and used 3 different densities of receptive fields to encode the signals in rank order code. The 3 different densities of receptive fields result in 1020, 2028 and 3036 neurons, respectively. For each signal tested, we used the order of the top *n* neurons to recover the signal. And for each *n*, we tested 100 different signals. In Figure 6(B), we show the mean SNR with the thick curve, and shading indicates the maximum and minimum SNR from the 100 different signals. As expected, by using more of the top ranked neurons, the recovery increases. However, with the same number of top neurons used, the recovery from the Kemeny rank space with smaller number of neurons performs better than from the ones with larger number of neurons. This suggests that each neuron’s order contains more information about the signal when the total number of neuron is smaller.

On the other hand, if we now change the x-axis to be the percentage of top ranked neurons to be used in the recovery, as shown in Figure 6C, the larger the Kemeny rank space is, the less percentage of neurons are required to reach the same level of SNR.

### 4.2 Effect of Quantization Noise of Spike Time

To evaluate the quantization noise, we again used 1d signal of 512 samples. We approximate the arrival of first spike from each neuron by the inverse of receptive field output, *i*.*e*.,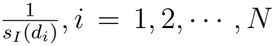. In other words, the arrival of the first spike time is inversely proportional to the strength of the output of the receptive field. Figure 6D shows the cumulative percentage of neurons that have fired a spike against elapsed time from stimulus onset. If the first spike arrival time exceeds 1 second, these neurons are considered to have not spiked (below spiking threshold). Note that only less than half of the neurons spiked due to the ON-OFF configuration. However, we can see that most spikes have arrived before 100 milliseconds.

We then quantized spike times into discrete bins with a bins size spanning from 0.1 millisecond to 50 milliseconds in order to test the effect of different quantization effect. The neurons whose spike arrival time falls onto the same bin are ranked with a tie. The rank is then used to decode the stimulus based on Algorithm D described in Section 2.3.3.

We randomly generated 100 different signals and for each signal we applied the different quantization levels mentioned above on the receptive field outputs. Figure 6E shows the mean SNR over the 100 repetitions for each quantization level. Error bars show 1 standard deviation and the SNR for each recover is shown as a green dot.

We can see that at quantization level 0.1ms, the recovery has similar quality as that from a rank obtained without quantization. Moreover, the recovery still exhibits a ∼20dB SNR even when the quantization level is at 10ms. At this level of quantization, the spike time from about 85-90% of the 1016 neurons are quantized into only 10 bins. This suggests that the rank-encoded signals are very robust against quantization of spike times that are relevant at physiological scale.

## 5 Discussions

In this paper, we have demonstrated that the Kemeny rank space as a viable working space for representing continuous visual stimuli while simultaneously performing discretization and quantization. In particular, we presented an algorithm based on linear programming that can be efficiently solved by interior point methods to reconstruct stimuli from the Kemeny rank space representation, with decreasing and negligible quantization error as the number of neurons increases. Additional reconstruction algorithms were also presented for decoding under different conditions, such as with ON-OFF neurons, with partial (top) rank function and under ranking procedure that involves quantization of scores. We showed that in all these cases that the original stimuli can be recovered robustly with a gradual decrease in recovery accuracy as the rank observation becomes more partial or quantized.

Pitti et al. has recently proposed another rank-based representation for information already represented in the digtial domain through ranking from randomized codebooks [28]. They have shown that the original code can be perfectly recovered from the rank codes using statistical inference. The work presented in this paper differs from [28] in several aspects. First, our approach considers representation of continuous stimuli, rather than discrete codes, in the Kemeny rank space. Second, we only use a single element in the Kemeny rank space instead of using multiple ranking from a number of randomized scoring systems. This is more natural when considering neural code at sensory periphery. Third, the decoding algorithm we proposed provide accurate reconstruction of the stimulus directly, mainly guaranteed by the use of receptive fields that constraints the ranking of different data items. Pitti et al’s method is based on obtaining many less accurate recoveries of scores and then combining them using statistical inference [28]. Despite these differences, these two complementary coding schemes provide the basis of working with both continuous sensory stimuli and discrete codes in the Kemeny rank space.

Moreover, we note that the essence of both approaches involves the recovery of the rank-score function [29, 30, 31, 32]. In our case, the rank-score function is accurately recovered directly, whereas in [28], rank-score functions for each scoring system are recovered from each rank separately but without consistency guarantee before they are combined to infer an accurate rank-score function for each of the scoring system. In contrast, in recovery based on LUT in rank-order coding, the rank-score function is learned from a large pool of natural images, thus not reflecting the true rank-score function for individual images encoded in the Kemeny rank space.

Our work also complements previous theoretical work that relies primarily on information theoretical analysis in understanding the capability of coding performance for rank-encoding [59]. Using decoding, we can evaluate the precision of rank-encoding and the performance under noise directly in the input space. We also expect that other types of time-to-first-spike code schemes that are developed recently [60] can be unified in our coding framework in the Kemeny rank space.

While decoding the rank-encoded images through our optimization algorithm offers an intuitive way of evaluating the information content preserved in the rank code, this computationally demanding algorithm is not likely what the brain will perform. However, knowing the power of stimulus representation in the Kemeny space opens new avenues for processing information in ways that has not been considered prevously in brain circuit. In particular, when ranking is the desired working space, combinatorial fusion analysis [30, 31, 34] has been applied in several contexts, including genomics [61], text processing [62], molecular science [63], drug discovery [33], quantum computing and engineering [64], DoS intrusion detection [65], bioinformatics [66], and contextual value alignment [36]. Recently, multi-layer combinatorial fusion [37, 67] has shown promising result and direction to process information and make decisions based on rank information.

We further note that the nodes in the Kemeny rank space *K*_*n*_ is a superset of the set of Bubble-sort Cayley graph space and the permutahedron (see Section B of Supplementary Material). The duality (between Euclidean score space and Kemeny rank space) facilitates robust algorithm such as combinatorial fusion, which includes combinatorial fusion analysis (CFA) and multilayer combinatorial fusion (MCF), in terms of RSF and CD. The RSF has several desired properties such as: (a) characterizing the information representation of a scoring system, (b) projection of the sample spaces, and (c) providing a crucial link for the architecture duality between the Euclidean score space and the Kemeny rank space (see Sections C1, C2, and C3 in Supplementary Material).

Even though this paper primarily focused on coding of visual stimuli, Kemeny rank space representation can be readily applied in many other sensory systems, including audition where a comparison can be achieved across frequency components, in olfaction where a number of studies have shown that the ranking can be used to represent odorant information in the several species at different stages of olfactory responses [23, 25, 68, 69], and in somatosensory systems.

The growing energy costs of current-generation AI systems have motivated the study of alternative computing architectures with reduced reliance on multipliers. Several proposals had explored the use of relative order as a basis for computation in the future of AI [70]. Evidences from experiments likewise suggest that firing order can complement firing rates in neural coding in human cortex [17]. In the mouse visual cortex, it was shown that spike sequence can be a more stable coding mechanism [71], while in the RGC it provides more relevant information than classical neural codes does [21]. As rank encoding can be naturally tied to event-based rapid processing such as networks of spiking neurons, subsequent processing of the stimuli encoded in the Kemeny rank space can operate with substantial power efficiency [72, 73, 74]. The results presented here, that rank-encoded stimulus can be faithfully recovered, provides a basis for computation in the Kemeny rank space.

## Data Availability Statement

The images used in the simulations are from the following Kaggle dataset: https://www.kaggle.com/datasets/prasunroy/natural-images [**?**] under CC BY-NC-SA 4.0 license.

## References

[1] Simon Thorpe, Denis Fize, and Catherine Marlot. Speed of processing in the human visual system. Nature, 381(6582):520–522, June 1996.

[2] Nixon M. Abraham, Hartwig Spors, Alan Carleton, Troy W. Margrie, Thomas Kuner, and Andreas T. Schaefer. Maintaining accuracy at the expense of speed: Stimulus similarity defines odor discrimination time in mice. Neuron, 44(5):865–876, 2004.

[3] Paul Szyszka, Jacob S. Stierle, Stephanie Biergans, and C. Giovanni Galizia. The speed of smell: Odor-object segregation within milliseconds. PLOS ONE, 7(4):1–4, 04 2012.

[4] Alexander Borst and Frédéric E Theunissen. Information theory and neural coding. Nature Neuroscience, 2(11):947–957, November 1999.

[5] Markus Meister and Michael J. Berry. The neural code of the retina. Neuron, 22(3):435–450, 1999.

[6] Matteo Carandini, Jonathan B. Demb, Valerio Mante, David J. Tolhurst, Yang Dan, Bruno A. Olshausen, Jack L. Gallant, and Nicole C. Rust. Do we know what the early visual system does? Journal of Neuroscience, 25(46):10577–10597, 2005.

[7] Laurence F. Abbott and Peter Dayan. Theoretical Neuroscience: Computational and Mathematical Modeling of Neural Systems. The MIT Press, 2001.

[8] Stefano Panzeri, Jakob H Macke, Joachim Gross, and Christoph Kayser. Neural population coding: combining insights from microscopic and mass signals. Trends in Cognitive Sciences, 19(3):162–172, March 2015.

[9] Hideaki Shimazaki. Neural coding: Foundational concepts, statistical formulations, and recent advances. Neuroscience Research, 214:75–80, 2025. Cell type census approaches to understanding structural and functional organization of neural circuits.

[10] Eric M Trautmann, Janis K Hesse, Gabriel M Stine, Ruobing Xia, Shude Zhu, Daniel J O’Shea, Bill Karsh, Jennifer Colonell, Frank F Lanfranchi, Saurabh Vyas, Andrew Zimnik, Elom Amematsro, Natalie A Steinemann, Daniel A Wagenaar, Marius Pachitariu, Alexandru Andrei, Carolina Mora Lopez, John O’Callaghan, Jan Putzeys, Bogdan C Raducanu, Marleen Welkenhuysen, Mark Churchland, Tirin Moore, Michael Shadlen, Krishna Shenoy, Doris Tsao, Barundeb Dutta, and Timothy Harris. Large-scale high-density brain-wide neural recording in nonhuman primates. Nature Neuroscience, 28(7):1562–1575, July 2025.

[11] Carsen Stringer and Marius Pachitariu. Analysis methods for large-scale neuronal recordings. Science, 386(6722):eadp7429, 2024.

[12] David K. Warland, Pamela Reinagel, and Markus Meister. Decoding visual information from a population of retinal ganglion cells. Journal of Neurophysiology, 78(5):2336–2350, 1997. PMID: 9356386.

[13] Mackenzie Weygandt Mathis, Adriana Perez Rotondo, Edward F. Chang, Andreas S. Tolias, and Alexander Mathis. Decoding the brain: From neural representations to mechanistic models. Cell, 187(21):5814–5832, 2024.

[14] Hermann Wagner, Sandra Brill, Richard Kempter, and Catherine E. Carr. Microsecond precision of phase delay in the auditory system of the barn owl. Journal of Neurophysiology, 94(2):1655–1658, 2005. PMID: 15843477.

[15] Michael J. Berry, David K. Warland, and Markus Meister. The structure and precision of retinal spike trains. Proceedings of the National Academy of Sciences, 94(10):5411–5416, 1997.

[16] V. J. Uzzell and E. J. Chichilnisky. Precision of spike trains in primate retinal ganglion cells. Journal of Neurophysiology, 92(2):780–789, 2004. PMID: 15277596.

[17] Weizhen Xie, John H Wittig, Julio I Chapeton, Mostafa El-Kalliny, Samantha N Jackson, Sara K Inati, and Kareem A Zaghloul. Neuronal sequences in population bursts encode information in human cortex. Nature, 635(8040):935–942, November 2024.

[18] Aurel A. Lazar and Yiyin Zhou. Reconstructing natural visual scenes from spike times. Proceedings of the IEEE, 102(10):1500–1519, 2014.

[19] Rufin Van Rullen and Simon J. Thorpe. Rate coding versus temporal order coding: What the retinal ganglion cells tells the visual cortex. Neural Computation, 13:1255–1283, 2001.

[20] Tim Gollisch and Markus Meister. Rapid neural coding in the retina with relative spike latencies. Science, 319(5866):1108–1111, 2008.

[21] Geoffrey Portelli, John M. Barrett, Gerrit Hilgen, Timothée Masquelier, Alessandro Maccione, Stefano Di Marco, Luca Berdondini, Pierre Kornprobst, and Evelyne Sernagor. Rank order coding: a retinal information decoding strategy revealed by largescale multielectrode array retinal recordings. eNeuro, 3(3), 2016.

[22] Rafi Haddad, Anne Lanjuin, Linda Madisen, Hongkui Zeng, Venkatesh N Murthy, and Naoshige Uchida. Olfactory cortical neurons read out a relative time code in the olfactory bulb. Nature Neuroscience, 16(7):949–957, 2013.

[23] Christopher D. Wilson, Gabriela O. Serrano, Alexei A. Koulakov, and Dmitry Rinberg. A primacy code for odor identity. Nature Communications, 8(1):1477, 2017.

[24] Alexander Egea-Weiss, Alpha Renner, Christoph J. Kleineidam, and Paul Szyszka. High precision of spike timing across olfactory receptor neurons allows rapid odor coding in drosophila. iScience, 4:76–83, 2018.

[25] Edmund Chong, Monica Moroni, Christopher Wilson, Shy Shoham, Stefano Panzeri, and Dmitry Rinberg. Manipulating synthetic optogenetic odors reveals the coding logic of olfactory perception. Science, 368(6497):eaba2357, 2020.

[26] Basabdatta Sen Bhattacharya and Stephen B. Furber. Biologically inspired means for rank-order encoding images: A quantitative analysis. IEEE Transactions on Neural Networks, 21(7):1087–1099, 2010.

[27] Francesco Galluppi and Steve Furber. Representing and decoding rank order codes using polychronization in a network of spiking neurons. In The 2011 International Joint Conference on Neural Networks, pages 943–950, 2011.

[28] Alexandre Pitti, Claudio Weidmann, and Mathias Quoy. Digital computing through randomness and order in neural networks. Proceedings of the National Academy of Sciences, 119(33):e2115335119, 2022.

[29] D. Frank Hsu, Jacob Shapiro, and Isak Taksa. Methods of data fusion in information retrieval: rank vs. score combination. DIMACS, 2002.

[30] D. Frank Hsu and Isak Taksa. Comparing rank and score combination methods for data fusion in information retrieval. Information Retrieval, 8(3):449–480, Jan 2005.

[31] D. Frank Hsu, Yun-Sheng Chung, and Bruce S. Kristal. Combinatorial Fusion Analysis: Methods and Practices of Combining Multiple Scoring Systems, pages 32–62. Ideal Group Inc., Hershey, PA, USA, 2006.

[32] D. Frank Hsu, Bruce S. Kristal, and Christina Schweikert. Rank-score characteristics (rsc) function and cognitive diversity. In Yiyu Yao, Ron Sun, Tomaso Poggio, Jiming Liu, Ning Zhong, and Jimmy Huang, editors, Brain Informatics, pages 42–54, Berlin, Heidelberg, 2010. Springer Berlin Heidelberg.

[33] Nan Jiang, Mohammed Quazi, Christina Schweikert, D. Frank Hsu, Tudor Oprea, and Suman Sirimulla. Enhancing admet property models performance through combinatorial fusion analysis. ChemRxiv, 2023. doi: 10.26434/chemrxiv-2023-dh70x.

[34] D. Frank Hsu, B. S. Kristal, and C. Schweikert. Combinatorial fusion analysis. Computer, 57(09):96–100, sep 2024.

[35] Eric Roginek, Jingyan Xu, and D. Frank Hsu. InFusionLayer: A CFA-based ensemble tool to generate new classifiers for learning and modeling. In 2024 IEEE 36th International Conference on Tools with Artificial Intelligence (ICTAI), pages 756–763, 2024.

[36] Yuanhong Wu, Djallel Bouneffouf, and D. Frank Hsu. Enhancing value alignment of llms with multi-agent system and combinatorial fusion. In ICASSP 2026 - 2026 IEEE International Conference on Acoustics, Speech and Signal Processing (ICASSP), pages 1756–1760, 2026.

[37] Landon Hurley, Bruce S. Kristal, Suman Sirimulla, Christina Schweikert, and D. Frank Hsu. Multi-layer combinatorial fusion using cognitive diversity. IEEE Access, 9:3919–3935, 2021.

[38] Richard H Masland. The fundamental plan of the retina. Nature Neuroscience, 4(9):877–886, September 2001.

[39] Dario L. Ringach. Mapping receptive fields in primary visual cortex. The Journal of Physiology, 558(3):717–728, 2004.

[40] A. L. Hodgkin and A. F. Huxley. A quantitative description of membrane current and its application to conduction and excitation in nerve. The Journal of Physiology, 117(4):500–544, 1952.

[41] Wulfram Gerstner, Werner M. Kistier, Richard Naud, and Liam Paninski. Neuronal Dynamics: From single neurons to networks and models of cognition. Cambridge University Press, 2014.

[42] Eugene M. Izhikevich. Dynamical Systems in Neuroscience: The Geometry of Excitability and Bursting. The MIT Press, 07 2006.

[43] Basabdatta Sen Bhattacharya and Steve Furber. Maximising information recovery from rank-order codes. In Belur V. Dasarathy, editor, Data Mining, Intrusion Detection, Information Assurance, and Data Networks Security 2007, volume 6570, page 65700C. International Society for Optics and Photonics, SPIE, 2007.

[44] Lisa J. Croner and Ehud Kaplan. Receptive fields of p and m ganglion cells across the primate retina. Vision Research, 35(1):7–24, 1995.

[45] Sam Cooler and Gregory W Schwartz. An offset ON–OFF receptive field is created by gap junctions between distinct types of retinal ganglion cells. Nature Neuroscience, 24(1):105–115, January 2021.

[46] I.J. Good. The number of orderings of n candidates when ties are permitted. The Fibonacci Quarterly, 13(1):11–18, 1975.

[47] O. A. Gross. Preferential arrangements. The American Mathematical Monthly, 69(1):4–8, 1962.

[48] Edward J. Emond and David W. Mason. A new rank correlation coefficient with application to the consensus ranking problem. Journal of Multi-Criteria Decision Analysis, 11(1):17–28, 2002.

[49] Ole Christensen. An Introduction to Frames and Riesz Bases. Birkhäuser Cham, 2016.

[50] Florian A. Potra and Stephen J. Wright. Interior-point methods. Journal of Computational and Applied Mathematics, 124(1):281–302, 2000. Numerical Analysis 2000. Vol. IV: Optimization and Nonlinear Equations.

[51] Andreas Wächter and Lorenz T. Biegler. On the implementation of an interior-point filter line-search algorithm for large-scale nonlinear programming. Mathematical Programming, 106(1):25–57, Mar 2006.

[52] Michael Taylor, John Guiver, Stephen Robertson, and Tom Minka. Softrank: optimizing non-smooth rank metrics. In Proceedings of the 2008 International Conference on Web Search and Data Mining, WSDM ‘08, pages 77–86, New York, NY, USA, 2008. Association for Computing Machinery.

[53] Aditya Grover, Eric Wang, Aaron Zweig, and Stefano Ermon. Stochastic optimization of sorting networks via continuous relaxations. In International Conference on Learning Representations, 2019.

[54] Marco Cuturi, Olivier Teboul, and Jean-Philippe Vert. Differentiable ranking and sorting using optimal transport. In H. Wallach, H. Larochelle, A. Beygelzimer, F. d’Alché-Buc, E. Fox, and R. Garnett, editors, Advances in Neural Information Processing Systems, volume 32. Curran Associates, Inc., 2019.

[55] Mathieu Blondel, Olivier Teboul, Quentin Berthet, and Josip Djolonga. Fast differentiable sorting and ranking. In Proceedings of the 37th International Conference on Machine Learning, ICML’20. JMLR.org, 2020.

[56] Sebastian Prillo and Julian Martin Eisenschlos. Softsort: a continuous relaxation for the argsort operator. In Proceedings of the 37th International Conference on Machine Learning, ICML’20. JMLR.org, 2020.

[57] Prasun Roy, Subhankar Ghosh, Saumik Bhattacharya, and Umapada Pal. Effects of degradations on deep neural network architectures, 2018.

[58] Eero P Simoncelli and Bruno A Olshausen. Natural image statistics and neural representation. Annual Review of Neuroscience, 24(Volume 24, 2001):1193–1216, 2001.

[59] Ibrahim Alsolami and Tomoki Fukai. Inherent trade-off in noisy neural communication with rank-order coding. Phys. Rev. Res., 6:L012009, Jan 2024.

[60] Lina Bonilla, Jacques Gautrais, Simon Thorpe, and Timothée Masquelier. Analyzing time-to-first-spike coding schemes: A theoretical approach. Frontiers in Neuroscience, 16, 2022.

[61] Christina Schweikert, Stuart Brown, Zuojian Tang, Phillip R. Smith, and D. Frank Hsu. Combining multiple chip-seq peak detection systems using combinatorial fusion. BMC Genomics, 13(8):S12, Dec 2012.

[62] Yanjun Li, D. Frank Hsu, and Soon M. Chung. Combining multiple feature selection methods for text categorization by using rank-score characteristics. In 2009 21st IEEE International Conference on Tools with Artificial Intelligence, pages 508–517, 2009.

[63] Yuanqing Tang, Zhi Li, Mansoor Ani Najeeb Nellikkal, Hamed Eramian, Emory M. Chan, Alexander J. Norquist, D. Frank Hsu, and Joshua Schrier. Improving data and prediction quality of high-throughput perovskite synthesis with model fusion. Journal of Chemical Information and Modeling, 61(4):1593–1602, Apr 2021.

[64] Jingyan Xu, Yuanhong Wu, Samuel Y.-C. Chen, Sean Pattern, Christina Schweikert, and D. Frank Hsu. Diversity-aware ensemble of quantum-classical models via combinatorial fusion. In QCE 26 - IEEE International Conference on Quantum Computing and Engineering (QCE 26), 2026.

[65] Evans Owusu, Mohamed Rahouti, Dinesh Verma, Yufeng Xin, D. Frank Hsu, and Christina Schweikert. Generalizable multi-model fusion for multi-class dos detection using cognitive diversity and rank-score analysis. ACM Trans. Priv. Secur., 28(3), August 2025.

[66] Matthew J. Sniatynski, John A. Shepherd, Lynne R. Wilkens, D. Frank Hsu, and Bruce S. Kristal. The dirac framework: Geometric structure underlies roles of diversity and accuracy in combining classifiers. Patterns, 5(3):100924, 2024.

[67] Yuanhong Wu, Yiwei Sun, Sarah Zahaykovich, Liya Fukushige, M. Uddin, Christina Schweikert, and D. Frank Hsu. Enhancing visual preference detection with eye movement gaze cascade and multilayer combinatorial fusion. In 2026 IEEE Conf. on Pervasive and Intelligent Computing (PICom), 2026.

[68] David Zwicker. Primacy coding facilitates effective odor discrimination when receptor sensitivities are tuned. PLOS Computational Biology, 15(7):1–22, 07 2019.

[69] Aurel A. Lazar, Tingkai Liu, Chung-Heng Yeh, and Yiyin Zhou. Modeling and characterization of pure and odorant mixture processing in the drosophila mushroom body calyx. Frontiers in Physiology, Volume 15 – 2024, 2024.

[70] Kwabena Boahen. Dendrocentric learning for synthetic intelligence. Nature, 612(7938):43–50, December 2022.

[71] Boris Sotomayor-Gómez, Francesco P. Battaglia, and Martin Vinck. Firing rates in visual cortex show representational drift, while temporal spike sequences remain stable. Cell Reports, 44(4), 2026/12/11 2025.

[72] Simon Thorpe, Arnaud Delorme, and Rufin Van Rullen. Spike-based strategies for rapid processing. Neural Networks, 14(6):715–725, 2001.

[73] Simon B. Laughlin and Terrence J. Sejnowski. Communication in neuronal networks. Science, 301(5641):1870–1874, 2003.

[74] Edgar Lemaire, Loïc Cordone, Andrea Castagnetti, Pierre-Emmanuel Novac, Jonathan Courtois, and Benoît Miramond. An analytical estimation of spiking neural networks energy efficiency. In Neural Information Processing: 29th International Conference, ICONIP 2022, Virtual Event, November 22–26, 2022, Proceedings, Part I, pages 574–587, Berlin, Heidelberg, 2022. Springer-Verlag.

