## Supplementary Material for "Discrete Neural Coding of Visual Stimuli in the Kemeny Rank Space"

[1] *Department of Computer and Information Science, Fordham University, New York, NY 10023, USA*
[2] *Laboratory of Informatics and Data Mining & Department of Computer and Information Science, Fordham University, New York, NY 10023, USA*
[*] *Corresponding authors. Email address: YZ: yiyin.zhou@fordham.edu, DFH: hsu@fordham.edu*


December 15, 2026

#### A Image Sampling and Reconstruction Using Frame

For the analysis below, let us disregard time information. We will not consider number of spikes or time to first spike. We will only consider an amplitude response (e.g. total synaptic current) for each neuron. A monotonically increasing function can be used to convert this amplitude response to number of spikes, and thus preserve the rank. A monotonically decreasing function can be used to convert this amplitude response to time to first spike, and thus also preserve the rank.

Let us denote an image as $I = I(x, y)$, $I \in \mathcal{L}^2(\mathbb{R}^2)$, the space of square integrable functions on $\mathbb{R}^2$. The response of a retinal ganglion cell (RGC) in the vertebrate retina or a simple cell in the primary visual cortex can be approximated by the result of a linear filtering

$$v_i = \iint_{\mathbb{R}^2} I(x, y) h_i(x, y) dx dy, \tag{1}$$

where $i$ is the index of the neuron and $h_i(x, y)$ is the receptive field associated with the $i$-th neuron.

If $h_i(x, y)$ is also square integrable, then

$$v_i = \langle I, h_i \rangle_{\mathcal{L}^2}. \tag{2}$$

In other words, each neuron's response $v_i$ can be viewed as a generalized sample of $I$ in the Hilbert space $\mathcal{L}^2$.

In [1, 2, 3], the choice of receptive fields are the Difference of Gaussian functions

$$h_i(x, y) = DoG_i(x, y) = \frac{1}{2\pi\sigma_1^2} e^{-\frac{(x-x_0)^2+(y-y_0)^2}{2\sigma_1^2}} - \frac{1}{2\pi\sigma_2^2} e^{-\frac{(x-x_0)^2+(y-y_0)^2}{2\sigma_2^2}} \tag{3}$$

where $\sigma_1$, $\sigma_2$ are the standard deviation of the two Gaussians and $x_0$ and $y_0$ are the center of the receptive field.

They proposed to use a sum of these receptive fields $h_i$ weighted by the measurement $s_i$ obtained it, as the reconstruction of the original image. Let us denote the reconstruction as $\hat{I}$

$$\hat{I}(x, y) = \sum_i v_i h_i = \sum_i \langle I, h_i \rangle_{\mathcal{L}^2} h_i. \tag{4}$$

However, they do not have a theoretical ground on achieving a good recovery of the image, as the DoG filters do not form an orthonormal basis in $\mathcal{L}^2$. In fact, in order for (4) to work, 1) $h_i, i \in \mathbb{N}$ need to form an overcomplete frame, and 2) the frame bound must be tight.

**Definition 1.** *A family of functions $h_i$ in a Hilbert Space $\mathcal{H}$ is called a frame if there exist $A > 0$, $B < \infty$ so that, for all $h_i \in \mathcal{H}$*

$$A\|h_i\|^2 \leq \sum_i |\langle h_i, I \rangle|^2 \leq B\|h_i\|^2, \tag{5}$$

*where $\|h_i\|^2 = \iint_{\mathbb{R}^2} |h_i(x, y)|^2 dxdy$. $A$ and $B$ are called frame bounds.*

When $0 < A \leq B < 2$, the family of wavelets can be treated as if it were an orthonormal basis, and the function can be recovered with good approximation using the following inversion formula:

$$\hat{I} \approx \frac{2}{A + B} \sum_i \langle h_i, I \rangle_{\mathcal{L}^2} h_i. \tag{6}$$

$(A + B)/2$ is a measure of the redundancy of the frame whereas $B/A$ is a measure of the tightness of the frame. When $B = A$, the frame is called a *tight frame* and the reconstruction by linear superposition using the above inversion formula is exact.

That is where the first approximation comes in. We are given the scores $v_i$ for each neuron $D_i$, how well is the reconstruct by the following formula?

$$\hat{I} = \sum_i v_i h_i \tag{7}$$

In other words, we are mapping an image $I \in \mathcal{L}^2$ to a vector of responses associated with $N$ neurons $\mathbf{v} \in \mathbb{R}^N, \mathbf{v} = [v_1, v_2, \cdots, v_N]$ by

$$v_i = \langle I, h_i \rangle, \tag{8}$$

and trying to obtain the inverse, mapping $\mathbf{v} \in \mathbb{R}^N$ back to $\mathcal{L}^2$ by

$$\hat{I} = \sum_i v_i h_i. \tag{9}$$

### B Kemeny Rank Space

#### B.1 Scoring Systems: Score Function, Rank Function, and Rank-score Function

Let $D$ be a set of $N$ data items, each can be an object, a subject, a category, a sample, or an instance, $D = \{d_1, d_2, \cdots, d_N\}$. A scoring system $A$ on the set $D$ of $N$ data items consists of a score function $s_A : D \to \mathbb{R}$ and

$$s_A(D) = \{s_A(d_1), s_A(d_2), \cdots, s_A(d_N)\}, \tag{10}$$

and a derived rank function by sorting the score values $s_A(d_i), d \in D$: $r_A : D \to \mathbb{N}$ and

$$r_A(D) = \{r_A(d_1), r_A(d_2), \cdots, r_A(d_N)\}. \tag{11}$$

The rank-score function is defined as:

$$f_A(i) = (s_A \circ r_A^{-1})(i) = s_A\left(r_A^{-1}(i)\right), \text{for } i \in \mathbb{N}. \tag{12}$$

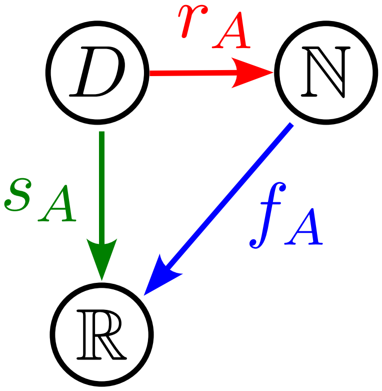


**Figure S1:** A Scoring system $A$ consists of three functions: score function $s_A : D \to \mathbb{R}$, derived rank function $r_A : D \to \mathbb{N}$, and the rank-score function $f_A : \mathbb{N} \to \mathbb{R}$ [4].

Scoring system $A$, which consists of a score function $s_A$, a rank function $r_A$ and a rank-score function $f_A$, has been used in a variety of domain application including computational/statistical learning and modeling, informatics and intelligent system, AI and machine learning, discovery and decision making as well as detection, classification, forecasting and prediction [5, 6, 7, 8].

For a set $D$ of $N$ data items, we need to distinguish two types of rank order representations: “ranking” and “ordering” of the $N$ data items in $D = \{d_1, d_2, \cdots, d_N\}$. For an example when $N = 3$ and $D = \{d_1, d_2, d_3\} = \{a, b, c\}$, Table S1(a) and S1(b) give the 6 rankings and orderings of the three item respectively. We first assume that the scoring system is an one-to-one function.

**Table S1:** (a) Ordering of $\{a, b, c\}$ and (b) Ranking of $\{a, b, c\}$

**(a)**

| | | | | | | |
|---|---|---|---|---|---|---|
| a | a | a | b | b | c | c |
| b | b | c | a | c | a | b |
| c | c | b | c | a | b | a |

**(b)**

| | | | | | | |
|---|---|---|---|---|---|---|
| a | 1 | 1 | 2 | 3 | 2 | 3 |
| b | 2 | 3 | 1 | 1 | 3 | 2 |
| c | 3 | 2 | 3 | 2 | 1 | 1 |

#### B.2 Bubble-sort Cayley Graph and Permutahedron

The set of all permutations of $(1, 2, \cdots, N)$ is a group denoted by the symmetric group of order $N$, $S_N$, with the composition $A \circ B$ as a binary operation between $A$ and $B$ where $(A \circ B)(i) = A(B(i))$. In this regard, a rank function $A$ on the data set $D, |D| = N$, is considered as a permutation $A$ of the set $[1, N]$ and is an element of the group $S_N$ [5].

Let $T_N$ be the subset of $S_N$ consisting of all $N - 1$ adjacent transposition. The Caley graph $Cay(S_N, T_N)$ is the graph with vertex set $V = S_N$ and edge set $E = \{(A, A \circ T) | A \in S_N, T \in T_N\}$. This graph is also called Bubble Sort Caley graph, and denoted by $B_N$ because the distance from vertex $A_1$ to vertex $A_2$ is equal to the number of adjacent interchanges (swaps) needed to take $A_1$ to $A_2$ using bubble sort [9]

The graph $B_N$ has many desirable properties including $(N - 1)$-regular, bipartite, recursively constructed and $(N - 1)$-connected. It was shown [10] that $B_N$ consists of $(N - 1)$ mututally independent Hamiltonian cycles. In Figure S2, we list $B_2, B_3$, and the two versions of $B_4$ [10, 5].

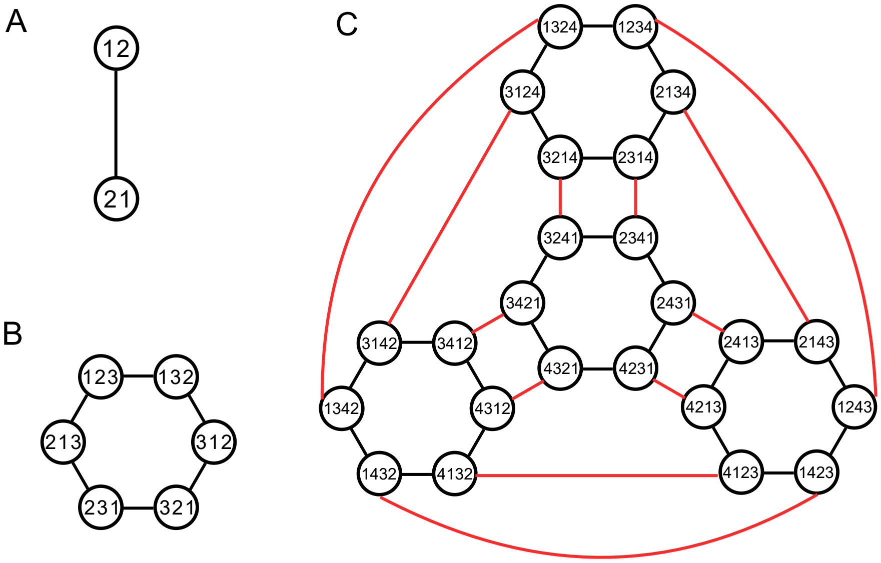


**Figure S2:** Bubble Sort Cayley graphs of order 2, 3 and 4. **(A)** $B_2$. **(B)** $B_3$. **(C)** $B_4$ recursively constructed by four copies of $B_3$ (see also [5]).

Although the space of permutation $S_N$ of the set $[1, N]$ does not have a linear ordering, it does have a natural partial ordering induced by two distance measures: Spearman's $\rho$

and Kendall's $\tau$ [11, 12]. It is also helpful to consider the $N!$ points (vertices) as lying on the surface of a geometric sphere in the Euclidean space of dimension $N-1$. Taking $(\lceil N \rceil, \lceil N \rceil, \cdots, \lceil N \rceil)$ as the center, where $\lceil N \rceil = \frac{N+1}{2}$, the permutahedron $\Pi_{N-1} \in \mathbb{R}^N$ is the convex hull of all vertices that are derived by permuting the coordinates of the vector $(1, 2, 3, \cdots, N)$ [12, 13, 14, 15, 16, 17, 18]. Figure S3 depicts $\Pi_2$ and $\Pi_3$ which are equivalent to the Bubble sort Cayley graph $B_3$ and $B_4$, respectively.

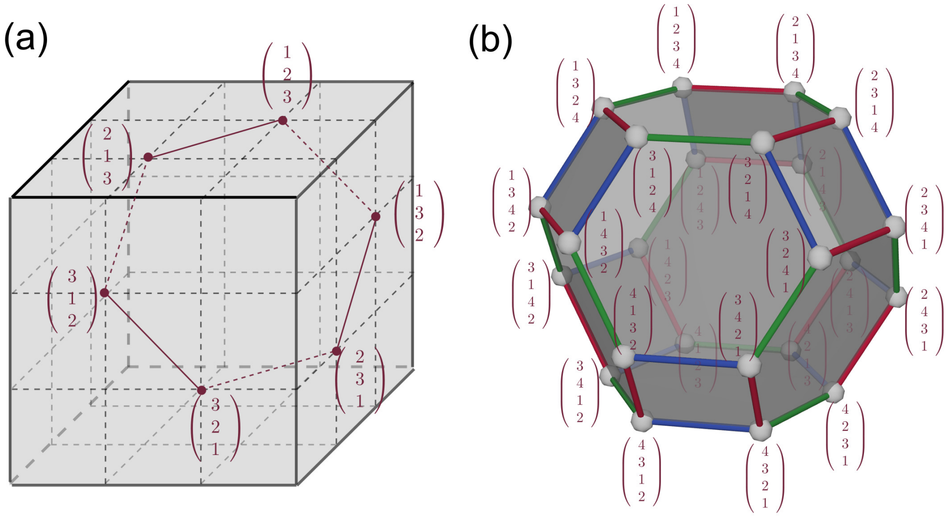


**Figure S3:** A Permutahedron (a) $\Pi_2$ and (b) $\Pi_3$ that are equivalent to $B_3$ and $B_4$, respectively (see also [11, 12, 13])

#### B.3 The Kemeny Rank Space

In the case that the score function $s_A$ of a scoring system $A$ is not a one-to-one function, the number of score function values $|\cup_{i=1}^{N} s_A(d_i)|$ is strictly less than $N$. In this case, tie ranking would occur. Kemeny and Snell [19, 20] proposed a distance metric $d_K$ which can handle ties. Since $d_K$ is calculated as sums of absolute values, it is not computationally practical. Edmond and Mason [21] defined a rank correlation $\tau_x$ using the half-flip concept in [20] and showed that $\tau_x$ and the Kemeny-Snell metric are equivalent. Moreover, instead of writing ranking for a data item, we write the ordering of the data items. For a weak order $A$ with or without ties on the data items $D = \{d_1, d_2, \cdots, d_N\}$, we define an $N \times N$ score matrix $a_{ij}$ as

$$a_{ij} = \left\{ \begin{array}{cc} 1 & \text{if } d_i \text{ is ranked ahead of or tie with } d_j \\ -1 & \text{if } d_i \text{ is ranked behind } d_j \\ 0 & \text{if } i = j \end{array} \right. \tag{13}$$

Then the rank correlation $\tau_x$, defined by [21], between two weak orders $A$ and $B$ is taken as the inner prodcut of their score matrix

$$\tau_x(A, B) = \frac{1}{N(N-1)} \sum_{i=1}^{N} a_{ij} b_{ij}. \tag{14}$$

By (13) and (14), $\tau_x(A, B) = 1 - \frac{2}{N(N-1)} d_K(A, B)$. Then we have

$$d_K(A, B) = N(N-1)\frac{(1 - \tau_x(A, B))}{2}, \tag{15}$$

which can be readily calculated.

The Kemeny rank space $\mathcal{K}_N$ on the data set $D = \{d_1, d_2, \cdots, d_N\}$ consists of all permutations of the set $[1, N]$ plus all other weak orders (ranking with ties). Figure S4 depicts the Bubble sort Cayley graph $B_3$ and the Kemeny rank space $\mathcal{K}_3$:

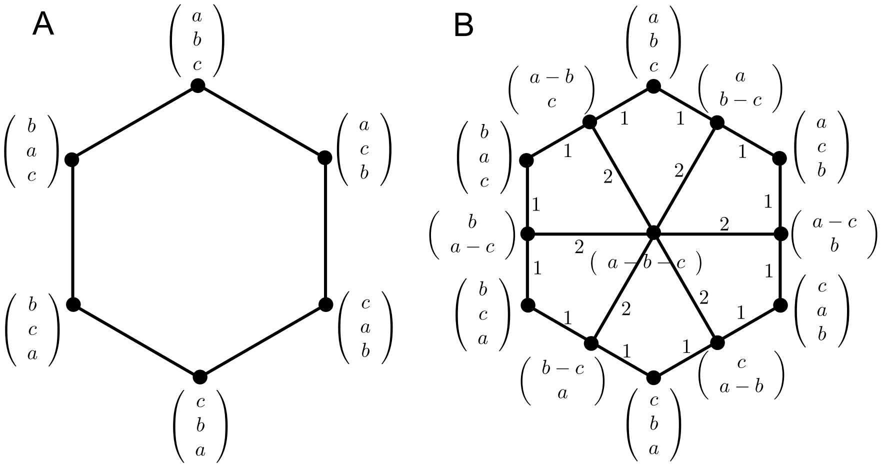


**Figure S4:** The Bubble-sort Cayley graph space $B_3$ and the Kemeny rank space $\mathcal{K}_3$ represented as ordering instead of ranking.

#### B.4 The Cardinality of $\mathcal{K}_N$

The Kemeny rank space $\mathcal{K}_N$ consists of both ordering and weak ordering (equivalently ranking and tie rankings) of $N$ objects. Due to its flexibility in representing preference data, the Kemeny-Snell distance matrix $d_{\mathcal{K}}$ has been widely used in rank aggregation problems and other real-world applications. It satisfies some fundamental metric axioms such as anonymity, commutativity, scalability, and the triangle inequality [19, 20]. The optimal solution to the rank aggregation problem also satisfies several social choice properties including Condorcet criterion, consistency, and neutrality [22, 23, 24].

The Kemeny rank space $\mathcal{K}_N$ was studied by Gross [25] as preferential arrangements of $N$ objects or distinguished decisions allowing indifference, and by Good [26] as ranking of $N$ candidates in a competition when ties are allowed. Both were able to obtain the cardinality of $\mathcal{K}_N$ as $g_N$ and $W(N)$, respectively, and showed its relation to a recurrence relation, a sum of expressions, or an expansion of a generating function.

In the study of the hypercube of transistors, Pippenger [27] calculated the total effective resistance $R_n$ of the $n$-dimensional hypercube as

$$
\begin{aligned}
R_n &= \sum_{k=0}^{n-1} \frac{1}{\left( \begin{array}{c} n \\ k \end{array} \right)(n-k)} = \frac{2}{n} + O\left(\frac{1}{n^2}\right) \\
&= \frac{2}{n}\left(1 + \frac{1}{n-1} + \frac{2}{(n-1)(n-2)} + \cdots + \frac{k!}{(n-1)(n-2)\cdots(n-k)}\right) + O\left(\frac{1}{n^{k+1}}\right).
\end{aligned}
\tag{16}
$$

This in turn gives the asymptotic expansion of $\frac{nR_n}{2}$ as:

$$
\frac{nR_n}{2} = r_0 + \frac{r_1}{n} + \frac{r_2}{n^2} + \cdots + \frac{r_k}{n^k} + O\left(\frac{1}{n^{k+1}}\right) \sim \sum_{N \geq 0} (r_N) \cdot \frac{1}{n^N}, \tag{17}
$$

where $r_N = \sum_{k=0}^{N} \left\{ \begin{array}{c} N \\ k \end{array} \right\} \cdot k!$, and $\left\{ \begin{array}{c} N \\ k \end{array} \right\}$ is the Stirling number of the second kind [28].

It was pointed out by Pippenger [27] that the coefficient $r_N$ has a combinatorial interpretation: it is the number of ways of ranking $N$ objects or candidates with tie ranking allowed. Moreover, $r_N$ is also the number of preferential arrangements of $N$ elements and $r_N$ is listed as the sequence A0000670 in N. Sloane's OEIS sequence. In addition, the coefficient $r_N$ is also derived as a recurrence relation, a sum of expressions, and the exponential generating function defined by $r(z) = \frac{1}{2-e^z}$ (see also [25, 26]).

We summarize the results for the cardinality of $\mathcal{K}_N$ in Table S2 with $N = 2$ to 10 and $|S_N| = N! = |B_N|$ = the number of points in the Bubble-sort Cayley graph (also see [25, 26, 27]).

**Table S2:** Number of points in $S_N$ and $\mathcal{K}_N$

| $N$ | 2 | 3 | 4 | 5 | 6 | 7 | 8 | 9 | 10 |
| --- | --- | --- | --- | --- | --- | --- | --- | --- | --- |
| $\lvert S_N \rvert$ | 2 | 6 | 24 | 120 | 720 | 5,050 | 40,320 | 362,880 | 3,028,800 |
| $\lvert \mathcal{K}_N \rvert$ | 3 | 13 | 75 | 541 | 4683 | 47,293 | 545,835 | 7,087,261 | 102,247,563 |

It was pointed out in [29] that these numbers $|\mathcal{K}_N|$ are also related to ordered Bell numbers or Euclid numbers as they might arise as the outcome of a horse race. These ordered numbers may be computed in a variety of different context: (a) counting certain plane trees with $N + 1$ totally ordered leaves [30], (b) as the ordered multiplicative partitions of a squarefree number [31]; (c) as the faces of all dimensions of a permutahedron [14]; and (d) as Cayley permutations [32].

Together with the Euclidean space $\mathbb{R}^N$, the Kemeny rank space $\mathcal{K}_N$ provides an architecture framework for efficient and effective algorithm such as combinatorial fusion analysis (CFA) [4, 33] in a variety of applications in computational learning and modeling, informatics and intelligent systems, as well as trustworthy and secure AI [6, 7, 8, 5, 34, 15].

### C Rank-score Function (RSF) and Architectural Duality (for Algorithmic Plasticity and Transformation (ADAPT))

As in Figure S1, the rank-score function (RSF) of a scoring system $A$ connects the rank value of the rank function $r_A$ and the score value of the score function of a data item. That is $f_A(i) = s_A(r_A^{-1}(i)) = (s_A \circ r_A^{-1})(i)$. Rank-score function $f_A$ of a scoring system $A$ has several distinctive characteristics including those in the following sections C.1, C.2 and C.3. Section C.4 illustrates the architectrual duality between Euclidean score space and Kemeny rank space. Within the duality, the rank-score function $f_A$ provides algorithmic plasticity for both score and rank combinations as well as for robust transformation between score function and rank function.

#### C.1 Rank-score function (RSF) $f_A$ (of the scoring system $A$) vs. the Cumulative Distribution Function (CDF) $g_A$ (of the Random Variable $X_A$)

Hurley et al. [5] pointed out certain relationship between RSF $f_A$ of a scoring system $A$ and CDF of the variable $X_A$. If the score function $s_A$ is an one-one function, then the rank function $r_A$ and the RSF $f_A$ are both one-to-one function. In this case, RSF graph $f_A$ is related to the CDF graph $g_A$ by rotating CDF graph counterclockwise by $90^\circ$ and interchanging $x-$ and $y-$coordinates [35]. Conversely, CDF graph can be obtained from RSF graph in the reverse order. This relationship seems to suggest a close similarity between these two concepts in informatics (RSF) and statistics (CDF), respectively. However, these two notions are quite different in content (structure) and context (applications).

We discuss the issue of context between RSF and CDF. Although CDF and RSF both cover the whole population $D = \{d_1, d_2, \cdots, d_N\}$ of the sample space (dataset items), they diverge in different context and applications. CDF involves the score values $\{s_A(d_i)|d_i \in D\}$ and its Distribution w.r.t. the percentage of samples greater than or equal to that score value. On the other hand, RSF considers the rank values $\{r_A(d_i)|d_i \in D\}$ and its relation (mapping) to the score values $\{s_A(d_i)|d_i \in D\}$. Closely examing Figure S5(C-D), we see that RSF has the advantage of using ranks as independent variable ($x$-coordinate). That facilitates the computation of diversity between scoring systems $A$ and $B$ which we will cover in subsection C.2. Moreover, since $f_A$ and $f_B$ are functions from $\mathbb{N}$ to $\mathbb{R}$, as depicted in Figure S1, Figure S5(A) and Figure S5(C), regardless of individual data item's rank, they are independent from the sample dataset $D$. Yet, we are still able to keep track of each of the data items in its rank number in scoring systems $A$ and $B$, respectively.

#### C.2 Rank-score Function (RSF) $f_A$ and Information Representation

We can see from Figure S1 and Figure S5 that RSF $f_A$ provides a crucial link between rank function values $r_A(d_i)$ and score function values $s_A(d_i)$ as $s_A(d_i) = (f_A \circ r_A^{-1})(d_i) =$

| $D$ | $s_A$ | $r_A$ | $s_B$ | $r_B$ |
|---|---|---|---|---|
| $d_1$ | 0.60 | 7 | 0.10 | $6^+$ |
| $d_2$ | 0.95 | 2 | 0.35 | 4 |
| $d_3$ | 0.90 | 3 | 1.00 | 1 |
| $d_4$ | 0.80 | $6^+$ | 0.03 | 9 |
| $d_5$ | 1.00 | 1 | 0.50 | $2^*$ |
| $d_6$ | 0 | 10 | 0.22 | 5 |
| $d_7$ | 0.80 | $4^*$ | 0.50 | $3^*$ |
| $d_8$ | 0.50 | $8^+$ | 0.10 | $7^+$ |
| $d_9$ | 0.80 | $5^*$ | 0.06 | 8 |
| $d_{10}$ | 0.50 | $9^+$ | 0 | 10 |

**(a)**

| $\mathbb{N}$ | $f_A$ | $D$ | $f_B$ | $D$ |
|---|---|---|---|---|
| 1 | 1.00 | $d_5$ | 1.00 | $d_3$ |
| 2 | 0.95 | $d_2$ | 0.50 | $d_5^*$ |
| 3 | 0.90 | $d_3$ | 0.50 | $d_1^*$ |
| 4 | 0.80 | $d_7^*$ | 0.35 | $d_2$ |
| 5 | 0.80 | $d_9^*$ | 0.22 | $d_6$ |
| 6 | 0.80 | $d_4^*$ | 0.10 | $d_1^+$ |
| 7 | 0.60 | $d_1$ | 0.10 | $d_8^+$ |
| 8 | 0.50 | $d_8^+$ | 0.06 | $d_7$ |
| 9 | 0.50 | $d_{10}^+$ | 0.03 | $d_4$ |
| 10 | 0 | $d_6$ | 0 | $d_{10}$ |

**(b)**

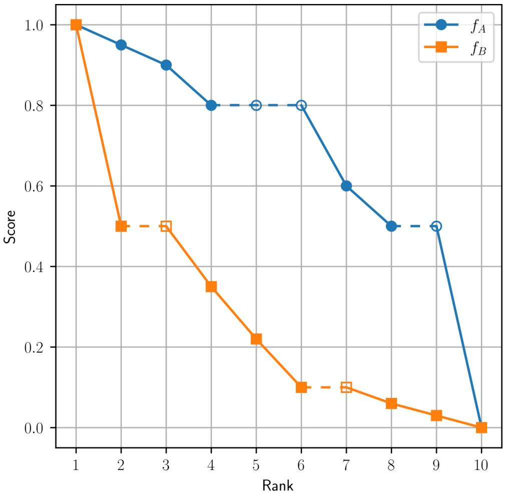


**(c)**

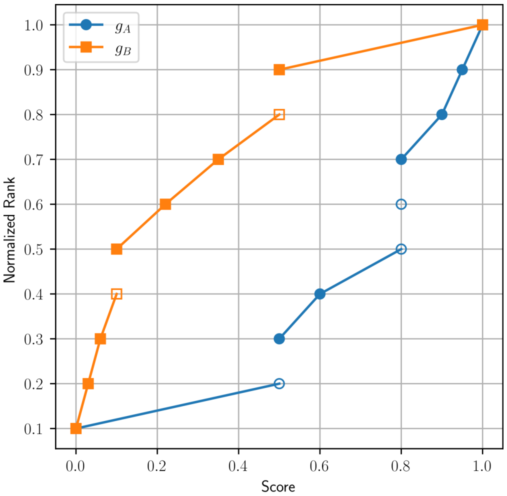


**(d)**

**Figure S5:** Rank-score functions $f_A$ and $f_B$ for scoring systems $A$ and $B$ v.s. CDF for random variables $X_A$ and $X_B$ w.r.t. dataset items $D = \{d_1, d_2, \cdots, d_{10}\}$. (A) and (B) are score functions $s_A, s_B$, their corresponding rank functions $r_A$ and $r_B$, as well as *RSF* $f_A$ and $f_B$. (C) and (D) are RSF $f_A$ and $f_b$ and CDF $g_A$ and $g_B$. (Note: $*$ and $+$ indicate ties.)

$f_A(r_A^{-1}(d_i))$, for $d_i \in D$. As such, the RSF $f_A$ of a scoring system $A$ on the dataset $D$ has the following two important roles: (a) characterizing the scoring (or ranking) behavior of the scoring system $A$, and (b) facilitating the measurement of scoring (or ranking) diversity (or dissimilarity) between two scoring systems $A$ and $B$.

For (a), we compare RSF graph $f_A$ to the power-law distribution for complex systems [36]. Power-law distribitions occur in many situations of (scientific) discovery and decision (making) including, among others, natural phenomena, scocial interacting networks, internet/www, and human cognition systems. However, it is a challenging problem fitting empirical data to power-law distribtion. For example, it was shown [37] that fitting to a power-law distribtion using graphical networks based on the linear fit on the log-log scale is biased and inaccurate while using maximum likelihood estimation (MLE) is more robust.

When a scoring syttem $A$ on a dataset $D$ is considered either at the attribute level (feature, parameter, etc.) or at the algorithm level (model, ML/AI, etc), the RSF $f_A$ is the distribution of score values w.r.t. their rank numbers. The question of whether or not (or how) an RSF $f_A$ of a scoring system $A$ can be fit to a power-law distribution is beyond the scope of this study. Here we only mention two of the distribtuions involving ranks: Zipf's Law (rank-frequency distribution w.r.t word count and languages) [38] and the Newcomb-Banford frequency of use of the different digits in natural numbers [39, 40, 41].

In addition, Beleevitch [42] offered a mathematical derivation on the statistical laws of linguistic distribution. A large class of statistical distribtuions was expressed in terms of rank. An expression was expanded into a Taylor series. A first-order truncation of the series resulted in Zipf's Law while a second-order truncation of the Taylor series would result in Mandelbrot's Law.

In the case of (b), suppose we have scoring systems $A$ and $B$ on the dataset $D$ with RSF $f_A$ and $f_B$, respectively. Two RSF's $f_A$ and $f_B$ are used to define the cognitive diversity (rank-score diversity (RSD)) $\mathrm{CD}(A, B)$ between scoring systems $A$ and $B$ (see [5, 33, 35]) with:

$$\mathrm{CD}(A, B) = d(F_A, f_B) = \frac{\left(\sum_{i=1}^{n} (f_A(i) - f_B(i))^2\right)^{\frac{1}{2}}}{n-2}. \tag{18}$$

The cognitive diversity $\mathrm{CD}(A, B)$ between scoring system $A$ and $B$ is analogue to but (quantitatively and qualitatively) different from the statistical data correlation (*e.g.*, Pearson's $\rho$, Spearman's $\gamma$, and Kendall's $\tau$) and computational inforamtion diversity (*e.g.*, Q-statistics, KW-variance, and double-fault) (see [33] for more details) (also see Figure S6).

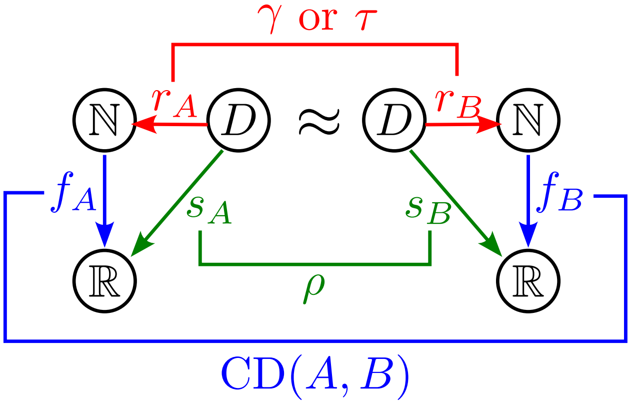


**Figure S6:** Comparison between score correlation (Pearson's $\rho$), rank coorelation (Spearman's $\gamma$ and Kendall's $\tau$), and rank-score diversity (cognitive diversity CD) (see also [5, 35]).

#### C.3 Rank-score Function (RSF) $f_A$ and Projection of Sample Spaces

For a scoring system $A$ on the dataset $D = \{d_1, d_2, \cdots, d_n\}$ of $n$ items, the score function $s_A$ is a function from $D$ to $\mathbb{R}$. The rank function $r_A$, a function from $D$ to $\mathbb{R}$, is derived by sorting the score values using elements in $D$ as the key (Figure S1). Let $\mathcal{F}_n$ be the set of all possible score functions $s_A$ on $D$, $|D| = n$. Let $\mathcal{B}_n$ and $\mathcal{K}_n$ be the set of all possible ranking $r_A$'s without tie and with ties, respectively. Let $\mathcal{F}_n^*$ be the subset of $\mathcal{F}_n$ consisting of all one-to-one score functions $s_A$ on $D$. Since every score function $s_A$ in $\mathcal{F}_n$ gives rise to a rank function $r_A$ in $\mathcal{K}_n$, we define a function $P : \mathcal{F}_n \rightarrow \mathcal{K}_n$ as $P(s_A) = r_A$. This function $P$ has the following properties:

(a) Function $P$ is a projection of the score function $s_A$ in Euclidean space to the rank function $r_A$ in Kemeny space, (b) Function $P$ is not an one-to-one function as many score functions $s_A$ in $\mathcal{F}_n$ can be mapped (projected) to the same rank function in $\mathcal{K}_n$ and, (c) if we restrict $P$ to the domain $\mathcal{F}_n^*$ consisting of only one-to-one score functions, the range of $P^* = P(\mathcal{F}_n^*) = \mathcal{B}_n$ is the Bubble-sort Cayley graph space which consists of rankings (permutations) without ties.

Figure S7 shows such a projection $P^*$ from $\mathcal{F}_3^*$ to $\mathcal{B}_3$. Figure S8 exhibits three samples in each of the six columns each with (a) two score functions in $\mathcal{F}_3^*$ and the derived (projected to) the same rank function in $\mathcal{B}_3$, and (b) their corresponding rank-score function graph in each example. We note in Figure S8 that two different score functions are projected to the same rank function in all but the 3rd example in which the two score functions are the same. We also note that 2nd, 4th and 6th examples have the same RSF graphs but different rank function $(213), (321)$, and $(132)$, repsepectively.

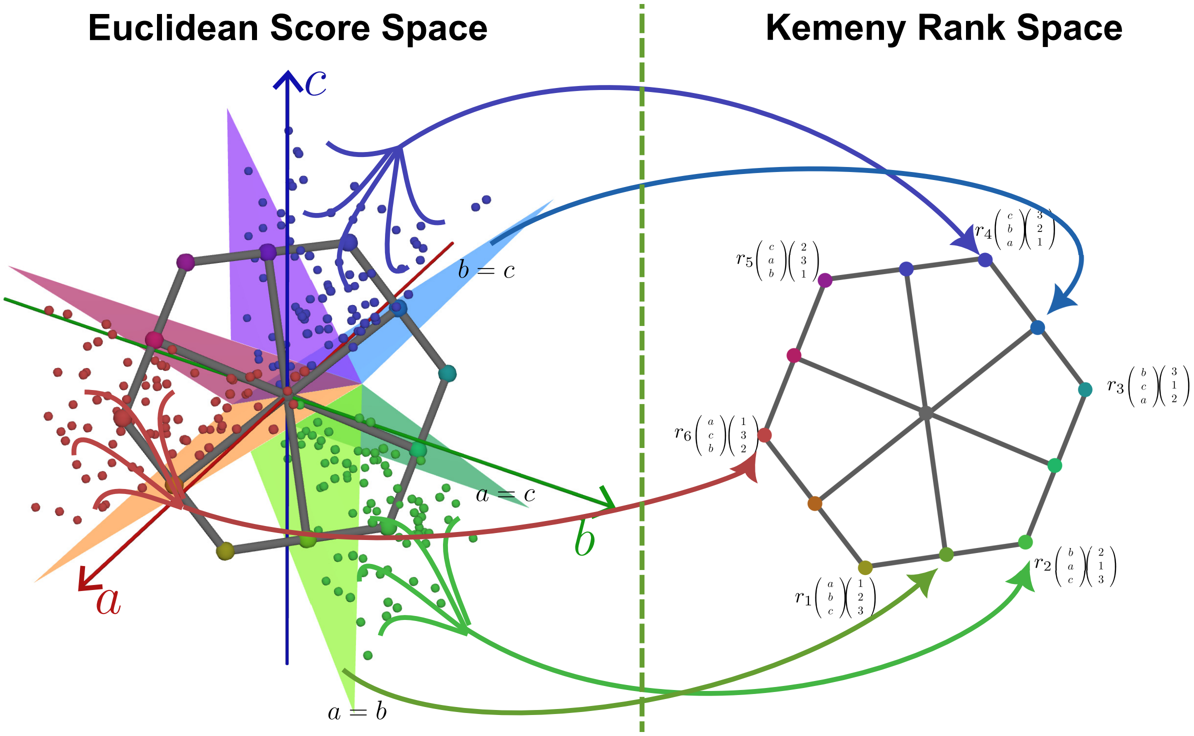


**Figure S7:** The mapping from the space of Euclidean score space $\mathcal{F}_3^*$ to the Kemeny rank space $\mathcal{K}_3$. (left) The 3-dimensional Euclidean space $(a, b, c)$ are divided by 3 planes $a = b$ (purple and light green), $b = c$ (blue and orange) and $a = c$ (red and dark green) intersecting on the line $a = b = c$. Each pair of neighboring half-planes form a polyhedral cone. (right) The Kemeny rank space with 3 data items and a total of 13 elements, as in Figure S4. All the score functions between a neighboring pair of half planes are mapped to a vertex on the hexagon in the rank function. Those score functions lying on a half plane are mapped to a node in the middle of edge of the hexagon. The score functios on the line $a = b = c$ in the Euclidean score space are mapped to the node in the center of the hexagon.

| $D$ | $s_{1,1}$ | $s_{1,2}$ | $r_1$ |
|---|---|---|---|
| $d_1$ | 1.0 | 1.0 | 1 |
| $d_2$ | 0.5 | 0.8 | 2 |
| $d_3$ | 0.0 | 0.0 | 3 |

| $D$ | $s_{2,1}$ | $s_{2,2}$ | $r_2$ |
|---|---|---|---|
| $d_1$ | 0.2 | 0.7 | 2 |
| $d_2$ | 1.0 | 1.0 | 1 |
| $d_3$ | 0.0 | 0.0 | 3 |

| $D$ | $s_{3,1}$ | $s_{3,2}$ | $r_3$ |
|---|---|---|---|
| $d_1$ | 0.0 | 0.0 | 3 |
| $d_2$ | 1.0 | 1.0 | 1 |
| $d_3$ | 0.8 | 0.2 | 2 |

| $D$ | $s_{4,1}$ | $s_{4,2}$ | $r_4$ |
|---|---|---|---|
| $d_1$ | 0.0 | 0.0 | 3 |
| $d_2$ | 0.1 | 0.2 | 2 |
| $d_3$ | 1.0 | 1.0 | 1 |

| $D$ | $s_{5,1}$ | $s_{5,2}$ | $r_5$ |
|---|---|---|---|
| $d_1$ | 0.8 | 0.3 | 2 |
| $d_2$ | 0.0 | 0.0 | 3 |
| $d_3$ | 1.0 | 1.0 | 1 |

| $D$ | $s_{6,1}$ | $s_{6,2}$ | $r_6$ |
|---|---|---|---|
| $d_1$ | 1.0 | 1.0 | 1 |
| $d_2$ | 0.0 | 0.0 | 3 |
| $d_3$ | 0.4 | 0.6 | 2 |

**(a)**

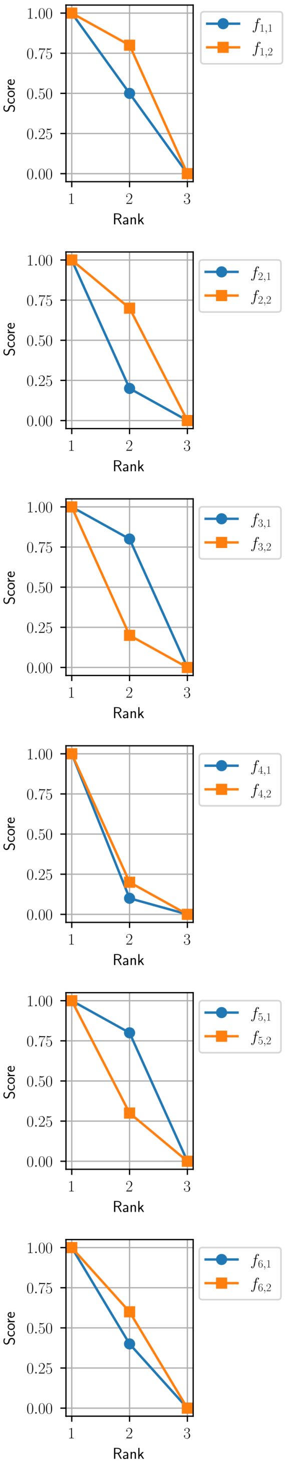


**(b)**

**Figure S8:** In each of the six examples: (a) two score functions are projected to the same rank function, and (b) their corresponding rank-score function graph in each example.

#### C.4 Rank-score Function (RSF) $f_A$ and Architecture Duality between Euclidean Score Space and Kemeny Rank Space

For a scoring system $A$ on the dataset $D = \{d_1, d_2, \cdots, d_n\}$, each of the score function $s_A$ and rank function $r_A$ is in the n-dimensional Euclidean space $\mathcal{F}_n$ ($\mathcal{F}_n^*$) and in the n-dimensional Kemeny space $\mathcal{K}_n$ (the Bubble-sort Caylay graph space $\mathcal{B}_n$), respectively (see C3). Figure S9 gives an example when $n = 10$ in $\mathcal{F}_{10}^*$: set of score functions on $D$ without tie scores. Recall that the rank function $r_A$ can be obtained by sorting the score function $s_A$ values in descending order and assigning the rank number in ascending order to the data item with the corresponding score. Conversely, if we know the RSF function $f_A$, $s_A$ can be recovered by $s_A(d_i) = f_A(r_A^{-1}(d_i)) = (f_A \circ r_A^{-1})(d_i)$.

A majority of the scientific discovery and decision making methods including computational learning and modeling, informatics, and ML/AI, involve score functions in the n-dimensional Euclidean space $\mathbb{R}^n$. Reasons for reluctance to, and challenges when consider, uisng ranking have been well documented. Spearman discussed, in his proposal for the Spearman's $\rho$ correlations, three disadvantages and three advantages of using the rank method [45]. Then Stuart, under the envisionment that rankings were subjected to severe criticism, found that the sample correlation between variate values and ranks is 0.94 for the normal distribution and 0.96 for the uniform distribution with a sample size as small as 25 [46]. These values increase, with the sample size, towards limit of 0.98 and 1.0 respectively.

We summarize these challenges researchers and practitioners faced when using ranking: (a) Score values are more precise, it tends to lose information when using ranks instead of scores; (b) Data scores in Euclidean space have well established properties such as distribution and measurement of distances; (c) When data items have tie scores (*i.e.*, tie rankings), it is a challenge to represent a tie ranking as a permuation or as an array.

For (a), let $A$ be a scoring system on the dataset $D = \{d_1, d_2, \cdots, d_n\}$ of $n$ items (samples). Convert the score function $s_A$ to a rank function $r_A$ seem to lose some information about the data items. However, the information entropy of the rank space $\mathcal{B}_n$ (or $\mathcal{K}_n$ when tie rankings are allowed) have at least $log_2(n!)$ (more in the case of $\mathcal{K}_n$) bits of information, which is bigger than $log(2^n) = nlog2$, where $n$ is the cardinality of $D$ [33]. With respect to (b), probability density function (PDF) and cumulative distribution function (CDF) have long been established for score function values according to normal, uniform, or other distributions (see also C.1). Moreover, in [47], rank correlation has been established since 1900's (see also C.2). On the other hand, in different discrete distance measurements among permutations (in $\mathcal{B}_n$) were discussed and compared. More recently, [18] defined the geodesic distance metric (GDM) between two permutations and shared that this metric fulfills all the requirements for a distance metric including the triangle inequality. Regarding the issue (c), Kemeny and Snell [20] proposed a distance metrix $d_{\mathcal{K}}$ that can handle ties (see also B.3). This metric, although satisfies all the axioms of a metric, is impractical as it is the sum of absolute values. Emond and Mason [21] defined an equivalent new rank correlation $\tau_x$ between two weak order (ranking with ties) (see also [33]).

With the development of networks interconnection (such as the internet) and wide spread application of the world-wide-web, in the last decades before the turn of the century, rank-

| $D$ | $s_A$ | $r_A$ |
|---|---|---|
| $d_1$ | 0.70 | 7 |
| $d_2$ | 0.95 | 2 |
| $d_3$ | 0.90 | 3 |
| $d_4$ | 0.75 | 6 |
| $d_5$ | 1.00 | 1 |
| $d_6$ | 0.00 | 10 |
| $d_7$ | 0.85 | 4 |
| $d_8$ | 0.50 | 8 |
| $d_9$ | 0.80 | 5 |
| $d_{10}$ | 0.45 | 9 |

**(a)**

| $\mathbb{N}$ | $f_A$ | $D$ |
|---|---|---|
| 1 | 1.00 | $d_5$ |
| 2 | 0.95 | $d_2$ |
| 3 | 0.90 | $d_3$ |
| 4 | 0.85 | $d_7$ |
| 5 | 0.80 | $d_9$ |
| 6 | 0.75 | $d_4$ |
| 7 | 0.70 | $d_1$ |
| 8 | 0.50 | $d_8$ |
| 9 | 0.45 | $d_{10}$ |
| 10 | 0.00 | $d_6$ |

**(b)**

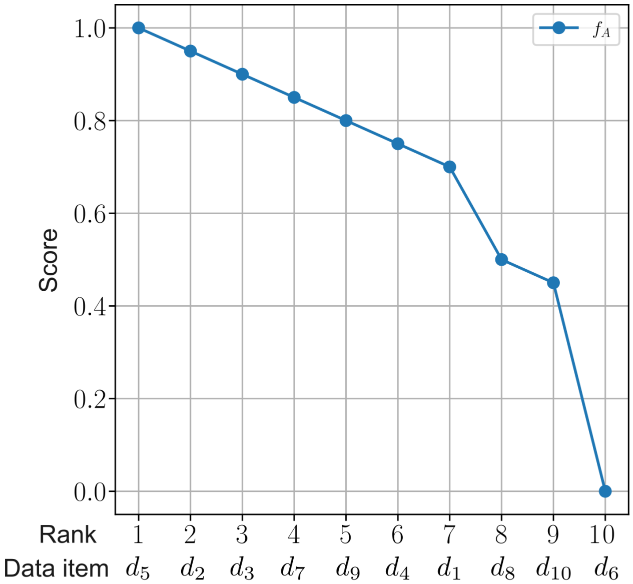



**(c)**

**Figure S9:** Scoring system $A$ on the dataset $D = \{d_1, d_2, \cdots, d_{10}\}$: (a) score function $s_A$ and rank function $r_A$, (b) rank-score function (RSF) [43, 44, 4] $f_A$, and (c) RSF graph with corresponding dataset items: rank $\{1, 2, 3, 4, 5, 6, 7, 8, 9, 10\}$ correspond to data items $\{d_5, d_2, d_3, d_7, d_9, d_4, d_1, d_8, d_{10}, d_6\}$. When rank is the x-axis, this graph corresponds to the graph of the Look-Up Table in rank-order coding (ROC) [1].

ing has experienced tremendous growth in a variety of applications including search engine ranking, website ranking, recommendation systems, sports competition, drug discovery, political candidate selection, social networks, evaluation, medical diagnosis, information and cyber security, equity ranking, and more [5, 33]. These include the following (among others): Marden [9], Diaconis [47], Liu [48], and Langville and Meyer [49, 50], Akbai and Escobedo [23] gave an overview and a parameterization-penalty framwork for rank aggregation with ties (*i.e.*, Kemeny rank space) in social choice. Schweikert et al. discussed preference prediction based on eye movement using multilayer combinitorial fusion (on Kemeny space) [51]. Zhong et al. showed improvement when combining multiple ranking systems on Kemeny space w.r.t. simulated and real data sets [52].

Ranking has played important role in population dynamics and network (complex systems) dynamics in temporal fashion. Using 1780 time series of mammals, birds, fish and insects, it was found [53, 54] that population growth rates are high at low population density but, contrary to previous predictions, decline rapidly with increasing population density, then become flat for all four taxa. Instead of rank-frequency distribtuion of words, [55] introduced a measure of how word ranks change in time, $d(k)$ where $k$ is the rank of the word. They calculated $d(k)$ for books published in six European languages since 1800 and found that it followed the lognormal distribution. Iñiguez et al [56] studies the dynamic of 30 ranking listings in natural, social, econimic and infrastructure systems consisting of millions of elements and explore their ranking dynamic when elements change their rank in time.

Recently, mixture-of-expert (M.E) and sparsely mixture-of-expert have been proposed to improve the scalability and efficiency of large language models [57, 58, 59]. Moreover, differential operators for scoring and ranking with $\mathcal{O}(n \log n)$ time and $\mathcal{O}(n)$ space complexity are constructed [60] as projection onto the permutahedron, the convex hull of permutations ($\mathcal{B}_n$ and $B_3$ in Figure S6).

### References


[1] Rufin Van Rullen and Simon J. Thorpe. Rate coding versus temporal order coding: What the retinal ganglion cells tells the visual cortex. *Neural Computation*, 13:1255–1283, 2001.

[2] Basabdatta Sen Bhattacharya and Steve Furber. Information recovery from rank-order encoded images. In *Proceedings of Biologially Inspired Information Fusion*, 2006.

[3] Basabdatta Sen Bhattacharya and Steve Furber. Maximising information recovery from rank-order codes. In Belur V. Dasarathy, editor, *Data Mining, Intrusion Detection, Information Assurance, and Data Networks Security 2007*, volume 6570, page 65700C. International Society for Optics and Photonics, SPIE, 2007.

[4] D. Frank Hsu, Yun-Sheng Chung, and Bruce S. Kristal. *Combinatorial Fusion Analysis: Methods and Practices of Combining Multiple Scoring Systems*, pages 32–62. Ideal Group Inc., Hershey, PA, USA, 2006.

[5] Landon Hurley, Bruce S. Kristal, Suman Sirimulla, Christina Schweikert, and D. Frank Hsu. Multi-layer combinatorial fusion using cognitive diversity. *IEEE Access*, 9:3919–3935, 2021.

[6] Evans Owusu, Mariyam Mapkar, Mohamed Rahouti, and Dinesh C. Verma. Robust intrusion detection with combinatorial fusion and generative artificial intelligence. *Computer*, 58(4):46–57, 2025.

[7] Jingyan Xu, Yuanhong Wu, Samuel Y.-C. Chen, Sean Pattern, Christina Schweikert, and D. Frank Hsu. Diversity-aware ensemble of quantum-classical models via combinatorial fusion. In *QCE 26 - IEEE International Conference on Quantum Computing and Engineering (QCE 26)*, 2026.

[8] Yuanhong Wu, Djallel Bouneffouf, and D. Frank Hsu. Enhancing value alignment of llms with multi-agent system and combinatorial fusion. In *ICASSP 2026 - 2026 IEEE International Conference on Acoustics, Speech and Signal Processing (ICASSP)*, pages 1756–1760, 2026.

[9] J. I. Marden. *Analyzing and Modeling Rank Data*. 1st ed. edition, 1995.

[10] Yuan-Kang Shih, Cheng-Kuan Lin, D. Frank Hsu, Jimmy J. M. Tan, and Lih-Hsing Hsu. The construction of mutually independent hamiltonian cycles in bubble-sort graphs. *International Journal of Computer Mathematics*, 87(10):2212–2225, 2010.

[11] Peter McCullagh. Models on spheres and models for permutations. In Michael A. Fligner and Joseph S. Verducci, editors, *Probability Models and Statistical Analyses for Ranking Data*, pages 278–283, New York, NY, 1993. Springer New York.

[12] G. L. Thompson. Graphical techniques for ranked data. In Michael A. Fligner and Joseph S. Verducci, editors, *Probability Models and Statistical Analyses for Ranking Data*, pages 294–298, New York, NY, 1993. Springer New York.

[13] Jun Zhang. Binary choice, subset choice, random utility, and ranking: A unified perspective using the permutahedron. *Journal of Mathematical Psychology*, 48(2):107–134, 2004.

[14] Günter M. Ziegler. *Lectures on Polytopes*. Graduate Text in Mathematics. Springer, 1995.

[15] Matthew J. Sniatynski, John A. Shepherd, Lynne R. Wilkens, D. Frank Hsu, and Bruce S. Kristal. The dirac framework: Geometric structure underlies roles of diversity and accuracy in combining classifiers. *Patterns*, 5(3):100924, 2024.

[16] Anders Björner, Michel Las Vergnas, Bernd Sturmfels, Neil White, and Gunter M. Ziegler. *Oriented Matroids*. Encyclopedia of Mathematics and its Applications. Cambridge University Press, 2 edition, 1999.

[17] P.H. Schoute. *Analytical Treatment of the polytopes regularly derived from the regular polytopes*. Verhandelingen der Koninklijke Akademie van Wetenschappen: Sectie 1. Joh. Müller, 1916.

[18] Yariv N. Marmor, Tamar Gadrich, and Emil Bashkansky. Accuracy of multi-experts’ prioritization under Mallows’ model of errors creation. *Quality Engineering*, 33(2):286–299, 2021.

[19] John G. Kemeny. Mathematics without numbers. *Daedalus*, 88(4):577–591, 1959.

[20] J.G. Kemeny and Snell J.L. *Mathematical Models in the Social Sciences*, chapter 2. Preference rankings an axiomatic approach, pages 9–23. The MIT Press, Cambridge, MA, 1962.

[21] Edward J. Emond and David W. Mason. A new rank correlation coefficient with application to the consensus ranking problem. *Journal of Multi-Criteria Decision Analysis*, 11(1):17–28, 2002.

[22] H. P. Young and A. Levenglick. A consistent extension of condorcet’s election principle. *SIAM Journal on Applied Mathematics*, 35(2):285–300, 1978.

[23] Sina Akbari and Adolfo R. Escobedo. Beyond Kemeny rank aggregation: A parameterizable-penalty framework for robust ranking aggregation with ties. *Omega*, 119:102893, 2023.

[24] Sina Akbari and Adolfo R. Escobedo. Approximate condorcet partitioning: Solving large-scale rank aggregation problems. *Computers & Operations Research*, 153:106164, 2023.

[25] O. A. Gross. Preferential arrangements. *The American Mathematical Monthly*, 69(1):4–8, 1962.

[26] I.J. Good. The number of orderings of n candidates when ties are permitted. *The Fibonacci Quarterly*, 13(1):11–18, 1975.

[27] Nicholas Pippenger. The hypercube of resistors, asymptotic expansions, and preferential arrangements. *Mathematics Magazine*, 83(5):331–346, 2010.

[28] J. Stirling. *Methodus Differentialis*. 1730.

[29] Jean-Marie De Koninck. *Thos Fascinating Numbers*. American Mathematical Society, 2009.

[30] A. Cayley. LVIII. On the analytical forms called trees.- part II. *The London, Edinburgh, and Dublin Philosophical Magazine and Journal of Science*, 18(121):374–378, 1859.

[31] Abe Sklar. On the factorization of squarefree integers. *Proceedings of the American Mathematical Society*, 3(5):701–705, 1952.

[32] M Mor and A.S Fraenkel. Cayley permutations. *Discrete Mathematics*, 48(1):101–112, 1984.

[33] D. Frank Hsu, B. S. Kristal, and C. Schweikert. Combinatorial fusion analysis. *Computer*, 57(09):96–100, sep 2024.

[34] Evans Owusu, Mohamed Rahouti, Dinesh Verma, Yufeng Xin, D. Frank Hsu, and Christina Schweikert. Generalizable multi-model fusion for multi-class dos detection using cognitive diversity and rank-score analysis. *ACM Trans. Priv. Secur.*, 28(3), August 2025.

[35] D. Frank Hsu, Bruce S. Kristal, and Christina Schweikert. Rank-score characteristics (rsc) function and cognitive diversity. In Yiyu Yao, Ron Sun, Tomaso Poggio, Jiming Liu, Ning Zhong, and Jimmy Huang, editors, *Brain Informatics*, pages 42–54, Berlin, Heidelberg, 2010. Springer Berlin Heidelberg.

[36] Aaron Clauset, Cosma Rohilla Shalizi, and M. E. J. Newman. Power-law distributions in empirical data. *SIAM Review*, 51(4):661–703, 2009.

[37] M L Goldstein, S A Morris, and G G Yen. Problems with fitting to the power-law distribution. *The European Physical Journal B - Condensed Matter and Complex Systems*, 41(2):255–258, September 2004.

[38] Germinal Cocho, Rosalío F. Rodríguez, Sergio Sánchez, Jorge Flores, Carlos Pineda, and Carlos Gershenson. Rank-frequency distribution of natural languages: A difference of probabilities approach. *Physica A: Statistical Mechanics and its Applications*, 532:121795, 2019.

[39] Frank Benford. The law of anomalous numbers. *Proceedings of the American Philosophical Society*, 78(4):551–572, 1938.

[40] Simon Newcomb. Note on the frequency of use of the different digits in natural numbers. *American Journal of Mathematics*, 4(1):39–40, 1881.

[41] Anton K. Formann. The newcomb-benford law in its relation to some common distributions. *PLOS ONE*, 5(5):1–13, 05 2010.

[42] V. Belevitch. On the statistical laws of linguistic distributions. *Annales de la Societe Scientifique de Bruxelles*, 73(111):310–326, 1959.

[43] D. Frank Hsu, Jacob Shapiro, and Isak Taksa. Methods of data fusion in information retrieval: rank vs. score combination. *DIMACS*, 2002.

[44] D. Frank Hsu and Isak Taksa. Comparing rank and score combination methods for data fusion in information retrieval. *Information Retrieval*, 8(3):449–480, Jan 2005.

[45] C. Spearman. The proof and measurement of association between two things. *The American Journal of Psychology*, 15(1):72–101, 1904.

[46] Alan Stuart. The correlation between variate-values and ranks in samples from a continuous distribution. *British Journal of Statistical Psychology*, 7(1):37–44, 1954.

[47] Persi Diaconis. Group representations in probability and statistics. *Lecture Notes-Monograph Series*, 11:i–192, 1988.

[48] Tie-Yan Liu. *Learning to Rank for Information Retrieval*. Springer Berlin, Heidelberg, 2011.

[49] Amy N. Langville and Carl D. Meyer. *Who's #1? The Science of Rating and Ranking*. Princeton University Press, 2012.

[50] Amy N. Langville and Carl D. Meyer. *Google's PageRank and Beyond: The Science of Search Engine Rankings*. Princeton University Press, 2006.

[51] Christina Schweikert, Louis Gobin, Shuxiao Xie, Shinsuke Shimojo, and D. Frank Hsu. Preference prediction based on eye movement using multi-layer combinatorial fusion. In Shouyi Wang, Vicky Yamamoto, Jianzhong Su, Yang Yang, Erick Jones, Leon Iasemidis, and Tom Mitchell, editors, *Brain Informatics*, pages 282–293, Cham, 2018. Springer International Publishing.

[52] X. Zhong, L. Hurley, S. Sirimulla, C. Schweikert, and D. F. Hsu. Combining multiple ranking systems on the generalized permutation rank space. In *2019 IEEE 5th International Conference on Big Data Intelligence and Computing (DATACOM)*, pages 123–129, 2019.

[53] John D. Reynolds and Robert P. Freckleton. Population dynamics: Growing to extremes. *Science*, 309(5734):567–568, 2005.

[54] Richard M. Sibly, Daniel Barker, Michael C. Denham, Jim Hone, and Mark Pagel. On the regulation of populations of mammals, birds, fish, and insects. *Science*, 309(5734):607–610, 2005.

[55] Germinal Cocho, Jorge Flores, Carlos Gershenson, Carlos Pineda, and Sergio Sánchez. Rank diversity of languages: Generic behavior in computational linguistics. *PLOS ONE*, 10(4):1–12, 04 2015.

[56] Gerardo Iñiguez, Carlos Pineda, Carlos Gershenson, and Albert-László Barabási. Dynamics of ranking. *Nature Communications*, 13(1):1646, March 2022.

[57] Noam Shazeer, Azalia Mirhoseini, Krzysztof Maziarz, Andy Davis, Quoc Le, Geoffrey Hinton, and Jeff Dean. Outrageously large neural networks: The sparsely-gated mixture-of-experts layer, 2017.

[58] William Fedus, Jeff Dean, and Barret Zoph. A review of sparse expert models in deep learning, 2022.

[59] Weilin Cai, Juyong Jiang, Fan Wang, Jing Tang, Sunghun Kim, and Jiayi Huang. A survey on mixture of experts in large language models. *IEEE Transactions on Knowledge and Data Engineering*, 37(7):3896–3915, 2025.

[60] Mathieu Blondel, Olivier Teboul, Quentin Berthet, and Josip Djolonga. Fast differentiable sorting and ranking. In *Proceedings of the 37th International Conference on Machine Learning*, ICML'20. JMLR.org, 2020.
